# Distinct contributions of weighted averaging and ICA denoising to timeseries stability and task sensitivity in multi-echo fMRI

**DOI:** 10.64898/2026.12.15.774246

**Authors:** Barbara Grosjean, Antoine Lutti, Leyla Loued-Khenissi

**Affiliations:** Center for Music in the Brain, Department of Clinical Medicine, Aarhus University & The Royal Academy of Music, Aarhus/Aalborg; Aarhus, Denmark; Department of Clinical Neurosciences, Lausanne University Hospital (CHUV) and University of Lausanne, Lausanne, Switzerland; Service universitaire de neuroréhabilitation (SUN), Department of Clinical Neurosciences, Lausanne University Hospital (CHUV) and University of Lausanne, Lausanne, Switzerland

**Keywords:** multi-echo fMRI, ICA denoising, temporal SNR, task fMRI, preprocessing

## Abstract

Multi-echo EPI raises the number of images acquired per unit time in fMRI timeseries and recovers BOLD signal in dropout-prone regions, features that can prove highly valuable to task-based paradigms. How best to process multi-echo EPI data for analysis remains unsettled, as it is unclear whether or how downstream task effects may be affected. Three pipelines are compared here across 138 runs, in decreasing degree of parsimony: the simplest sums echoes before preprocessing; an intermediate scheme performs T2*-weighted averaging; and a third additionally applies ICA denoising to the timeseries. Compared to simple summation, weighted averaging slightly lowered median tSNR across the whole brain, but increased tSNR in cortical areas affected by signal dropout. ICA denoising supplied a large gain in median tSNR. Task sensitivity was then assessed on two robust benchmarks present in an fMRI dataset: face and motor processing. The pipeline operations offered specific contributions, but not in a uniform way between the two benchmarks: weighted averaging increased mean response amplitude for both to a similar degree, with significant gains in supplementary motor area, bilateral thalamus and left cerebellum, alongside increases in bilateral fusiform cortex, bilateral occipital face area, bilateral posterior superior temporal sulcus and right amygdala. ICA denoising increased whole-brain corrected extent for both benchmarks without significantly changing mean response amplitude in either network or in any region tested; amygdala responses however were numerically lower after ICA denoising while remaining significant under small-volume correction. ICA denoising therefore improved timeseries stability and increased spatial extent, whereas task response amplitude changed significantly only at the weighted averaging step.

## 1 Introduction

Functional MRI is constrained by its trade-offs. Spatial resolution trades against temporal resolution, whole-brain coverage limits both, and increases in any of these lower the signal-to-noise ratio (SNR), because the BOLD signal that fMRI ultimately measures is a small and noisy fraction of the total signal. Additionally, magnetic field inhomogeneities in cognitively relevant areas such as the orbitofrontal cortex or the medial temporal lobe lead to a shortening of the effective transverse relaxation time (T2*) and a net signal loss in images acquired at a single echo time.

Multi-echo acquisition provides a solution to this problem by sampling the BOLD signal at several echo times (TE) within each repetition time (for review see Kundu et al., 2017). Multi-echo images can be combined into one timeseries with higher BOLD sensitivity, i.e. response amplitude relative to image noise, than any single echo (Poser et al., 2006). However, preprocessing choices for multi-echo data can have consequences for downstream task signal (Buur et al., 2008), especially at higher magnetic field strengths, where shorter T2* induces greater dropout (Poser & Norris, 2009). Echo combination can be conducted early in the preprocessing pipeline, either by a simple summation or by weighted averaging that maximizes BOLD response amplitude (Poser et al., 2006). With weighted averaging, the weights are estimated from the voxel-wise value of T2* and are maximum where the echo time matches T2*. In regions with comparably long values of T2*, the late-echo images, which exhibit lower signal-to-noise ratios (SNR), are upweighted. Signal stability in an fMRI timeseries, measured by the temporal signal-to-noise ratio (tSNR), may therefore be expected to be reduced by weighted averaging. In regions where magnetic field inhomogeneities reduce T2*, early-echo images, which exhibit higher SNR, are upweighted, which may increase tSNR. Weighted averaging has been reported to bring small gains in single-subject BOLD sensitivity over simple summation (Kettinger et al., 2016), while the latter is a more parsimonious means of echo combination. To further enhance BOLD sensitivity, combined echo images can be subjected to an independent component analysis (ICA) to remove components that do not follow the expected BOLD-related signal change across echo times (Kundu et al., 2017). ICA denoising is expected to improve temporal stability through a reduction of the noise level. In the multi-echo ICA (ME-ICA) implementation of the widely used tedana package (DuPre et al., 2021), echo combination is conducted using weighted averaging.

The benefits of multi-echo fMRI are convincing for resting-state studies, where data-driven denoising can be especially valuable. ME-ICA has delivered gains in the reliability of functional connectivity and in the precision of individual functional architecture mapping (Lynch et al., 2020). But the benefits are not uniform across the brain: they are gated by local susceptibility and tissue type (Halai et al., 2025), and this effect heterogeneity, which has physical causes independent of study design, can be especially problematic for task-based fMRI, where hypotheses are often based on a priori regions. Benefits are also contingent on the comparator, since how large an advantage ME-ICA confers depends on the baseline it is set against (Giubergia et al., 2025). Task-based benchmarks have demonstrated benefits of ME-ICA across block and rapid event-related designs, although reliable detection of individual short events remains difficult even after ICA denoising (Gonzalez-Castillo et al., 2016). This remaining difficulty does not establish that ICA denoising removes those events or that an optimally combined series would recover them better. In an event-related task, variance correlated with a phenomenon may be what the analysis seeks, but the classification of non-BOLD components in ICA operations may be blind to those features. Multi-echo task data is increasingly openly available (DuPre et al., 2016), yet there is a paucity of systematic, matched benchmarking studies on how to preprocess the data to optimize the capture of effects of interest. Existing task-based evaluations provide important evidence, but remain limited across processing choices, experimental designs and anatomical targets, leaving researchers with little guidance on whether improvements in SNR or denoising translate into changes in the task responses that studies seek to measure. Thus the field needs additional evidence on how different pipelines may impact downstream task effects, and not only timeseries quality (Mikl et al., 2026).

Here we compare three preprocessing pipelines of multi-echo EPI data: SimpleSum, where echoes are summed before a standard preprocessing workflow; Optcom, where echo images are optimally combined to maximize BOLD response amplitude; and ME-ICA, which adds ICA denoising to that same series. We ask what each step gives and takes in two respects: temporal stability of the timeseries, and the amplitude and spatial extent of task-evoked responses. Whether weighted averaging and ICA denoising lead to increased task-response amplitude or corrected spatial extent remains an empirical question. We address these questions first with global and regional timeseries metrics, and then with two canonical BOLD responses present in the same task: face and motor processing. These benchmarks provide established anatomical expectations against which to examine the pipeline effects, but do not establish the true amplitude of the underlying neural response. We therefore ask whether the pipeline effects are consistent across regions and benchmark responses, without assuming that a larger response or a more extensive statistical map is necessarily more accurate. The SimpleSum-to-Optcom comparison evaluates the transition between workflows; the Optcom-to-ME-ICA comparison isolates the additional denoising step.

## 2 Methods

### 2.1 Participants and data

Data were drawn from a dual-task perceptual uncertainty study across two sessions. Participants were recruited from the University of Geneva student population (18 men and 18 women; mean age 27.3 years, SD 7.6, range 18 to 50). All gave written informed consent, and the study was approved by the cantonal research ethics committees of Vaud (CER-VD) and Geneva (CCER). Participants underwent multi-echo fMRI during two perceptual tasks, one on cube orientations and another on face detection and their emotion classification. Each task session comprised two runs, 144 in total across 36 participants. Of these, 138 were retained: two people did not return for the face task and the cube session of another was acquired with the wrong EPI sequence. For the face-processing task, 34 participants were therefore available, with 33 retained for analysis; one was excluded for excessive head motion. The task data provided contrasts on face processing during stimulus presentation; and motor processing at two button press timepoints. Quality-control metrics were computed across all 138 runs.

### 2.2 MRI acquisition

Imaging was performed on a Siemens MAGNETOM 3T (Numaris/X VA30A) at the Fondation Campus Biotech Geneva. Functional data used a multi-echo EPI sequence at 2.5 mm isotropic resolution, TR 2100 ms, 46 transversal slices (interleaved), three echoes at TE 13.20, 34.40 and 55.58 ms, flip angle 74 deg, multiband acceleration factor 2, in-plane GRAPPA acceleration 2, phase partial Fourier 7/8, bandwidth 2204 Hz/px, A>>P phase-encoding, and 403 to 615 volumes per run (median 504). A T1-weighted MPRAGE was acquired for normalization (1 mm isotropic, TR 2200 ms, TE 2.98 ms, TI 900 ms, flip angle 9 deg). A gradient-echo field map (2.5 mm, TR 550 ms, TE 4.92 and 7.38 ms) was acquired for each run. Two functional runs were acquired per session.

### 2.3 Preprocessing pipelines

Three pipelines were compared on multi-echo data, diverging in 1) how the echoes were combined and 2) ICA denoising following weighted averaging. The conventional pipeline (“SimpleSum”) summed the three echoes into a single series before any preprocessing, then applied slice-timing correction, realignment and unwarping, coregistration to the T1, normalization to 2 mm MNI space and 8 mm FWHM Gaussian smoothing. Head-motion parameters for this pipeline were estimated by SPM realignment of the summed series. The two other pipelines shared a common starting point. Each echo was slice-time corrected. Head motion was then estimated by Statistical Parametric Mapping (SPM12; Wellcome Centre for Human Neuroimaging, London, UK; https://www.fil.ion.ucl.ac.uk/spm/) realignment of the first echo, and the resulting rigid-body transformations were applied to the other two, so that all three series were resampled with identical parameters, giving one motion-corrected series per echo. With Optcom, these realigned echoes were combined into a single series by a T2*-weighted average that maximizes BOLD response amplitude, with weights computed from the local value of T2* (Posse et al., 1999). For both the Optcom and ME-ICA pipelines, the realigned echoes were passed to tedana v25.1.0 (DuPre et al., 2021), with the three echo series and their echo times as the specified arguments, so that all remaining parameters employed tedana defaults. Within tedana, the T2* maps required for weight estimation were computed from the log-linear regression of log signal intensity on echo time. An adaptive mask was also created, recording, per voxel, how many echoes had usable signal. Optimal combination, T2* estimation and removal of the rejected components used every voxel with a valid first echo. Classification of ICA components as BOLD or non-BOLD was restricted to locations valid in all three echoes.

For the denoised pipeline (“ME-ICA”), the optimally combined series was reduced in dimensionality by TE-dependent PCA, with the number of components selected by an AIC moving-average (stationary Gaussian) model-order criterion (Li et al., 2007); this step performs dimensionality reduction only. The retained components were then decomposed by FastICA (scikit-learn; single decomposition, fixed seed 42, up to 500 iterations with up to 10 restarts on non-convergence) into spatially independent components. Each component’s signal was refit across the three echoes against the two competing models of echo-time behavior, TE-dependence (the R2*/BOLD model, summarized by the Kappa metric) and TE-independence (the S0/non-BOLD model, summarized by Rho), and components were classified as accepted or rejected by tedana’s default decision tree (tedana_orig), which reproduces the original ME-ICA selection logic (Kundu et al., 2013, 2017). Components classified as non-BOLD were removed from the optimally combined series; no global-signal control or rejected-component orthogonalization was applied. The resulting denoised series is the ME-ICA pipeline.

The Optcom and ME-ICA series then underwent: distortion correction by applying a run-specific voxel-displacement map, coregistration to the T1, normalization to 2 mm MNI space using the deformation field from T1 segmentation, and 8 mm FWHM smoothing. Optcom was taken immediately before ICA denoising from the same tedana workflow that produced the denoised series. The Optcom-to-ME-ICA differences therefore isolate the additional denoising step. The SimpleSum-to-Optcom contrast reflects the change in echo-combination weighting, from simple summation to a T2*-weighted average, together with the accompanying difference between the summed-series and first-echo realignment backbones; it is therefore read as the aggregate effect of moving from a conventional single-series workflow to a multi-echo optimally combined one.

### 2.4 Pipeline Comparisons - Overview

Pipeline comparisons proceeded as follows. We first extracted and compared timeseries signal stability metrics on preprocessed images. We then compared these values across the brain, to identify potential regional differences in pipeline effects. Finally, we compared univariate analysis results on two canonical benchmarks, face and motor processing, using preprocessed images from the three pipelines. Throughout, the comparison was decomposed into the Optcom step (Optcom minus SimpleSum) and the denoising step (ME-ICA minus Optcom), with the full-pipeline difference (ME-ICA minus SimpleSum) reported alongside. These measures are summarized in Table 1.

**Table 1.** Summary of outcome measures and statistical analyses used to compare the three preprocessing pipelines (SimpleSum, Optcom, ME-ICA). Each measure is decomposed into the Optcom step (Optcom minus SimpleSum) and the denoising step (ME-ICA minus Optcom), with the full-pipeline difference (ME-ICA minus SimpleSum) reported alongside.

| **Measure** | **What it captures** | **Statistic (unit)** | **Level** |
|---|---|---|---|
| **Timeseries stability** |  |  |  |
| Temporal SNR (tSNR) | Temporal stability: signal mean divided by its standard deviation over time | Median voxelwise ratio; % change, paired t, d_z | Run; paired tests across participants (n = 36); whole-brain and 67 regions |
| Regional tSNR | Spatial distribution of the tSNR change across the brain | Median tSNR; % change per region | 67 Harvard-Oxford regions |
| Per-echo weighting and T2* | T2*-matched echo weights and their relaxation times | Weight (0 to 1), T2* (ms); Spearman rho vs tSNR change | 67 Harvard-Oxford regions |
| **Task benchmarks** |  |  |  |
| Whole-brain response maps (Face and Motor) | Spatial extent and location of the corrected group-level task response | Voxels at p_FWE < .05 (random field theory), Peak T; MNI coordinate | Group (n = 33) |
| Map agreement (Dice) | Overlap of the thresholded maps between pipelines for each effect | Dice coefficient (0 to 1), pairwise | Group (n = 33) |
| Voxelwise paired comparison between pipelines | Where a step changes the first-level statistic or the response amplitude | Voxels at p_FWE < .05 in each direction (random field theory), Peak T; MNI coordinate | Group (n = 33); whole brain, first-level t and PSC |
| Small-volume correction in network ROIs | Whether the response survives correction inside each predefined sphere | Peak-level p_FWE within sphere (random field theory) | Group (n = 33); 8 Face and 9 Motor spheres |
| Face-network ROI PSC | First-level task response in the face network | Percent signal change (%); RM-ANOVA F, partial eta-squared; paired t, d_z; one-sample t against zero | Subject (n = 33), 8 ROIs |
| Motor-network ROI PSC | First-level task response in the motor network | Percent signal change (%); RM-ANOVA F, partial eta-squared; paired t, d_z; one-sample t against zero | Subject (n = 33), 9 ROIs |
| PSC change, Face network against Motor network | Whether a given step changes PSC more in one network than in the other | Per-subject % change referenced to SimpleSum (Optcom step) or Optcom (denoising); paired t between networks | Subject (n = 33); 8 Face and 7 Motor ROIs |

### 2.5 Timeseries stability

#### 2.5.1 Run-level quality control (QC)

QC metrics were extracted from three series per run: the echo-summed series (SimpleSum), the optimally combined series before ICA denoising (Optcom) and the optimally combined denoised series (ME-ICA).

Temporal signal-to-noise ratio (tSNR) was computed for each voxel as the mean of its signal over time divided by the standard deviation of that same signal over time. The whole-brain summary was the median of these voxelwise ratios within the shared mask, so the metric is a mean-over-standard-deviation ratio at the voxel level and a median across voxels at the summary level.

#### 2.5.2 Statistical analysis of QC metrics

Pipelines were compared with paired tests. The 138 runs are nested within 36 participants. tSNR was therefore first averaged within person and the comparisons computed across the 36 aggregated values (df = 35). The comparison was split into the Optcom step (Optcom minus SimpleSum), the denoising step (ME-ICA minus Optcom) and the full-pipeline difference (ME-ICA minus SimpleSum). Every comparison is reported with the paired t statistic, p value and Cohen’s d_z, the within-subject effect size given by the mean difference divided by its standard deviation (d_z = t/√N). Descriptive summaries are reported across all runs; the paired tests use the per-participant averages. The QC sample comprised 36 participants; the task-response analyses used the 33 retained face-task participants described above.

#### 2.5.3 Regional (atlas-based) SNR

To test whether pipeline differences were spatially uniform or concentrated in particular regions, run-level tSNR was extracted within 67 regions of a combined Harvard-Oxford cortical and subcortical atlas (the 48-region cortical atlas at 25% probability together with subcortical gray-matter structures, brainstem, ventricles and white matter, at 2 mm). For each region the summary computed was the median voxelwise tSNR, because a few voxels with almost no signal fluctuation produce large tSNR values that inflate the mean.

#### 2.5.4 Estimation of the echo weights

For the simple summation, all echo images were assigned equal weights (1). For the weighted averaging, the weights were instead estimates of the amplitude of a putative BOLD response, calculated from the value of T2* at each voxel according to: TE_n exp(−TE_n/T2*), where TE_n is the echo time of echo image *n* (Posse et al., 1999) (Figure 1B, C). The weights were subsequently normalized across echoes. To describe the weighting across the brain, the maps of the weights and T2* were averaged across the voxels of each of the 67 regions to give one regional value per quantity. The regional weights and T2* values were then related to the regional tSNR change from SimpleSum to Optcom (Spearman), to describe how that change is distributed across the brain.

**Figure 1.**
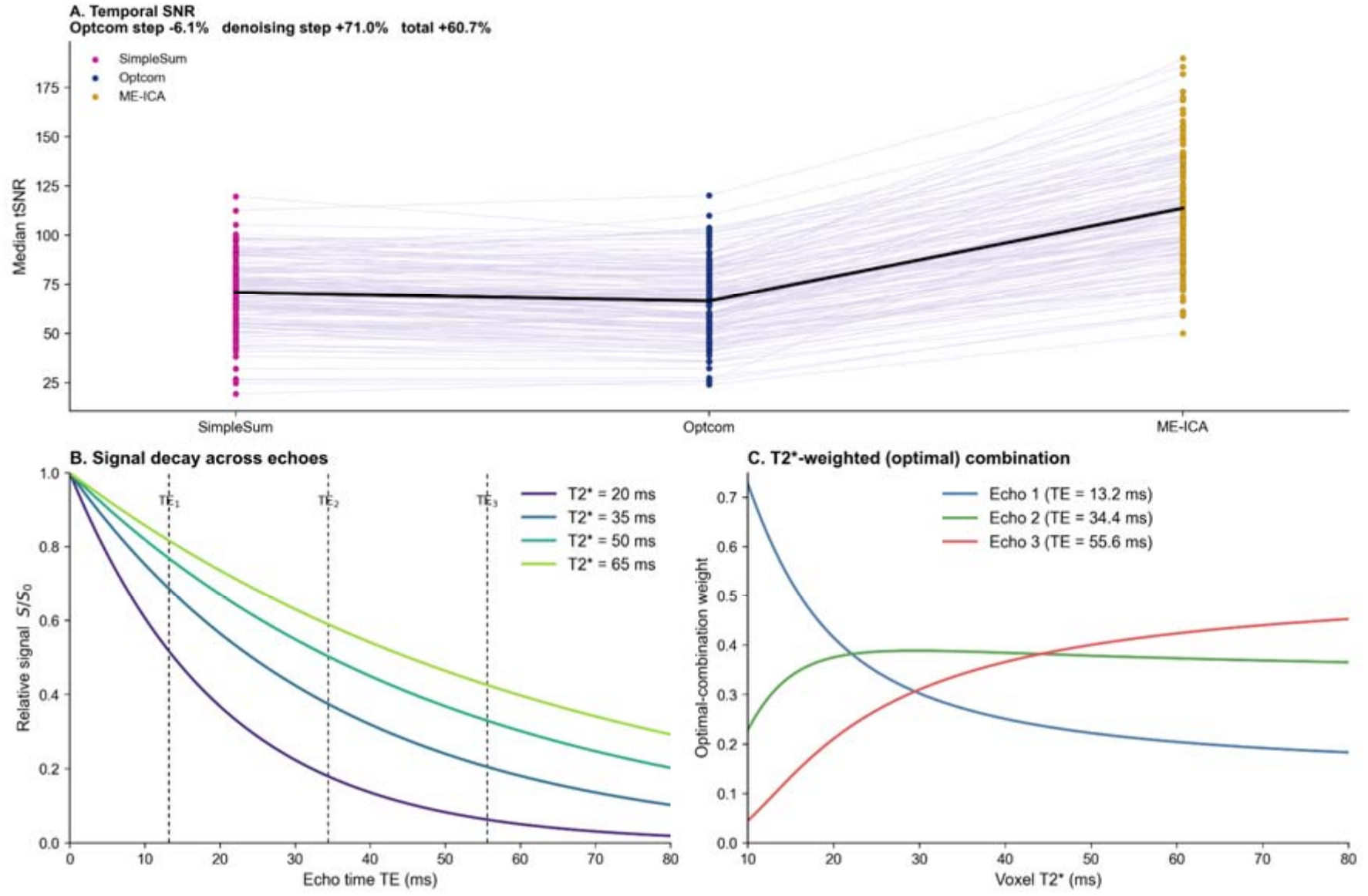
Run-level quality control across the pipeline stages and the basis of Optcom (n = 138 runs). (A) Median temporal SNR for every run under SimpleSum, Optcom and ME-ICA, with each run connected across stages (thin lines) and the pipeline mean overlaid (bold line); the stepwise percentage changes for the Optcom, denoising and full-pipeline steps are annotated. (B) Analytic signal decay, S/S0 = exp(−TE/T2*), for representative T2* values, with the three echo times of the EPI data (13.2, 34.4, 55.6 ms) marked. (C) Optcom weights as a function of voxel T2*: short-T2* dropout-prone voxels up-weight the early echo while long-T2* voxels up-weight the later echoes.

### 2.6 Task benchmarks

#### 2.6.1 Face processing contrast

The face processing contrast was pulled from the face task, where participants viewed faces. On each trial a grayscale image of a person (Chicago face database; Ma et al., 2015), appeared for 200 ms on 45 trials. The first-level face contrast modeled the onset of face stimulus presentation with zero duration, capturing the canonical face processing response (Face contrast).

#### 2.6.2 Motor contrast

Manual responses recorded during the same task supplied a second benchmark. Participants held a four-button box across both hands, and after viewing the face, were asked to report whether or not they saw a face; and whether it was happy or angry, providing two button press onsets for each trial, that are repurposed here as the Motor contrast. Onset durations were entered as 0s events. Because a response was made on every trial, the pooled response regressor also marks every trial onset, with the resulting map read as motor processing. This benchmark engages a canonical, well-localized system whose anatomy is not susceptibility-prone, and therefore offers a counterpoint to the ventral and medial temporal regions expected in the face processing contrast.

#### 2.6.3 First-level model

First-level general linear models were estimated separately for each participant and pipeline in SPM12 (TR = 2.1 s), with two sessions per model. Each session contained three zero-duration event regressors: onset of face stimulus presentation, onset of the first response and onset of the second response. Events were convolved with the canonical hemodynamic response function without temporal or dispersion derivatives, and no parametric modulators were included. Each session additionally contained 18 RETROICOR cardiac and respiratory regressors (third-order cardiac, fourth-order respiratory and first-order interaction terms; Glover et al., 2000; Kovářová & Mikl, 2025), computed from pulse and respiration recordings (BIOPAC) with the TAPAS PhysIO toolbox (Kasper et al., 2017) and six rigid-body motion parameters, giving 24 nuisance columns; motion parameters came from summed-series realignment for SimpleSum and echo-1 realignment for Optcom and ME-ICA. Models used a 128-s high-pass filter, FAST serial-correlation correction, no global scaling and an explicit intracranial-volume mask. Two prespecified t-contrasts, applied across both sessions, tested the face-onset regressor and the two response-onset regressors.

#### 2.6.4 Group-level whole-brain comparison

One-sample t-tests were evaluated per pipeline and per contrast. Maps were thresholded at voxel-level family-wise error (p_FWE < .05, SPM random-field theory; Worsley et al., 1996), with no extent minimum. Suprathreshold counts, cluster totals, peak statistics and their coordinates were tabulated, and pairwise agreement between thresholded maps was quantified with the Dice coefficient. For each corrected map, we additionally calculated the three-way conjunction and the number of voxels exclusive to each pipeline. Suprathreshold voxels were labeled with AAL3 (Rolls et al., 2020), from which we obtained the number of represented regions and the regions shared across all three pipelines. Suprathreshold extent, cluster counts, Dice coefficients, conjunctions and region labels describe one group map per pipeline; they are reported as descriptive comparisons and no inferential test between pipelines was applied to them.

Differences between pipelines were also tested voxelwise over the whole brain. For each participant and contrast, two first-level maps were used: the t statistic, and percent signal change computed voxelwise as in section 2.6.7. Difference images were formed for the Optcom step (Optcom minus SimpleSum) and the denoising step (ME-ICA minus Optcom), within the voxels inside the first-level mask of both pipelines. Each set of difference images entered a one-sample t-test across participants (n = 33), equivalent to a paired t-test, evaluated in each direction separately at voxel-level p_FWE < .05 with no extent minimum. Clusters were labeled with AAL3.

#### 2.6.5 Face-network region-of-interest analysis

Eight spheres of 8 mm radius, taken bilaterally, sampled the core and extended face network, with coordinates from an ALE meta-analysis of 77 experiments (Müller et al., 2018). The core comprised the fusiform face area (left −42, −52, −20; right 40, −52, −22), the occipital face area (right 48, −82, −6; left −48, −82, −6) and the posterior superior temporal sulcus (right 52, −52, 6; left −52, −52, 6); the amygdala (left −20, −8, −14; right 20, −6, −16) was included from the extended system as the dropout-prone medial-temporal node. Left occipital face area and left posterior superior temporal sulcus were mirrored from the corresponding right-hemisphere peaks. These eight regions served both the amplitude analysis and the small-volume correction.

#### 2.6.6 Motor-network region-of-interest analysis

Nine spheres of the same 8 mm radius sampled the motor system, with coordinates from a quantitative meta-analysis of 142 execution experiments (Hardwick et al., 2018). Primary motor cortex (−38, −22, 56; 40, −18, 60) and SMA proper (−2, 0, 54) formed the cortical core, with lobule VI of the cerebellum (−24, −54, −24; 20, −54, −24) completing it. Putamen (−26, −6, 0; 24, −4, 8) and thalamus (−14, −20, 6; 14, −18, 6) sampled the striatal-input and thalamic-relay stations of the cortico-basal-ganglia-thalamocortical motor circuit (Alexander et al., 1986). Every site was paired across hemispheres apart from the midline SMA. These nine regions served both the amplitude analysis and the small-volume correction.

#### 2.6.7 Region-based Percent Signal Change (PSC)

Each subject’s contrast image was divided voxelwise by the session baseline of its own model (the mean of the constant-term coefficients), scaled to a percentage, and averaged within each region. Per region, the three pipelines entered a one-way repeated-measures analysis of variance, with omnibus p values Holm-corrected across regions. Three planned paired comparisons were then run in every region: Optcom against SimpleSum; ME-ICA against Optcom; and ME-ICA against SimpleSum. These were Holm-corrected across the three, and Cohen’s d_z is reported for each. One-sample tests against zero were used descriptively, without correction for multiplicity, to classify whether a response was present in each sphere under each pipeline.

#### 2.6.8 Small-volume correction

Small-volume tests used SPM random-field theory within the same 8 mm spheres used for the percent signal change analysis: eight for face processing and nine for motor processing. Within each sphere, the T map was first thresholded at voxel-level p < .001 uncorrected (one-tailed); the highest surviving T value was identified, the sphere’s search volume was converted to resels using the model smoothness and spm_resels_vol, and a peak-level family-wise corrected probability was computed with spm_P. The uncorrected cut served only to identify candidate peaks; inference rested on the corrected probability. Peaks with p_FWE < .05 within the sphere were considered significant.

#### 2.6.9 Face and motor processing – benchmark effect comparison

Because both benchmarks came from the same participants, the face-processing and motor networks could be compared directly. For each participant, percent signal change (PSC) differences between pipelines were first averaged across the ROIs included in each network. Changes were evaluated separately for the Optcom step (Optcom − SimpleSum) and the denoising step (ME-ICA − Optcom). To express these changes relative to the response amplitude of the corresponding lower pipeline, each participant’s mean PSC change was divided by the aggregate group mean PSC of the lower pipeline: SimpleSum for the Optcom step and Optcom for the ME-ICA step. This yielded a proportional change expressed as a percentage of the reference response.

The set included all eight face spheres and the seven motor spheres with a response under SimpleSum (one-sample p < .05, uncorrected). Paired tests across participants then queried whether a given pipeline difference moved one network (face, motor) more than the other. To relate temporal stability to response amplitude, each participant’s whole-brain median tSNR difference at a given step (face session) was correlated with the matching change in network-mean PSC (Spearman); these four tests are exploratory and uncorrected.

## 3 Results

### 3.1 Timeseries stability

#### 3.1.1 Whole-brain tSNR

Run-level temporal SNR was compared across 138 runs for all three pipelines. Median tSNR was 70.7 under SimpleSum, 66.4 under Optcom and 113.5 under ME-ICA; paired tests were computed across the 36 participants, not the 138 runs. Optcom lowered median tSNR by a small but statistically reliable amount (Optcom minus SimpleSum −4.3, −6.1%; t(35) = −5.2, p < .001; d_z = −0.86), whereas ME-ICA raised it sharply (ME-ICA minus Optcom +47.2, +71.0%; t(35) = 20.4, p < 1e-20; d_z = 3.39), for a full-pipeline increase of 42.9 (+60.7%; t(35) = 16.9, p < 1e-17; d_z = 2.81), with ME-ICA higher than SimpleSum in every one of the 138 runs (Figure 1A; Table 2). Across the 138 runs, PCA retained a median of 54 components (range 27 to 178), which ICA then decomposed. The decision tree accepted a median of 30 (13 to 73) and rejected 23 (11 to 105). The rejected set accounted for a median of 86.4% of the variance in that decomposition (34.1 to 99.0%). With 28 model columns per run, a median of 94.4% of the degrees of freedom remained under SimpleSum and Optcom (range 93.1 to 95.4%), against 89.4% after removal of the rejected components under ME-ICA (77.1 to 92.4%). Values for each run are given in Table S5.

**Table 2.**
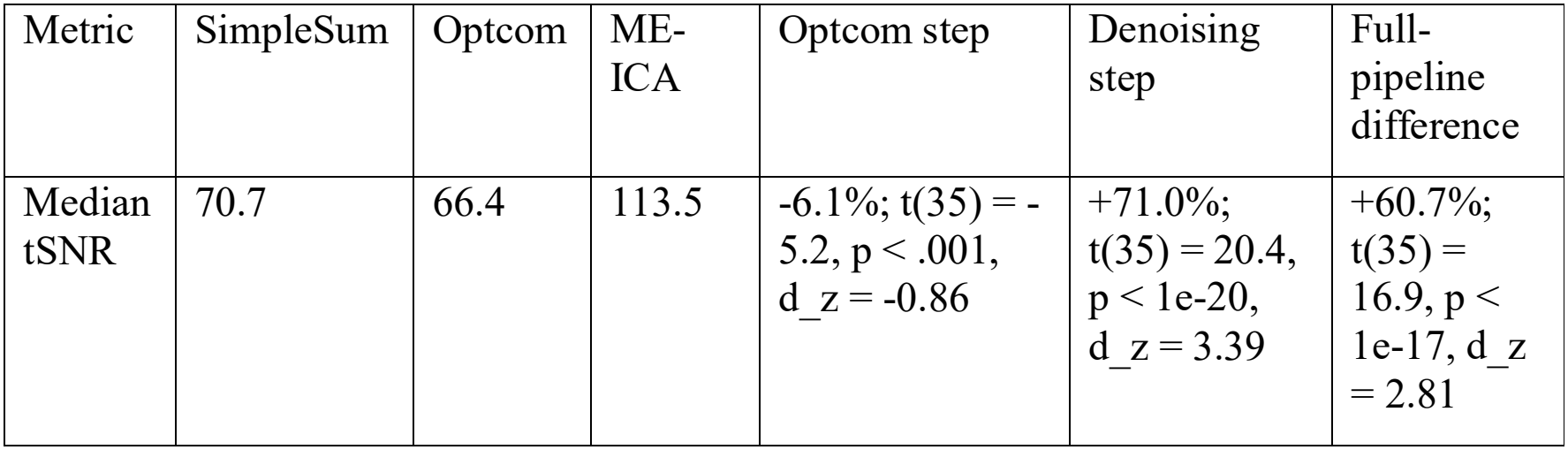
Quality control across the three pipelines. Per-pipeline values are means over the 138 runs, and the percentages describe the same sample; the paired t and Cohen’s d_z are computed across the 36 participants (df = 35) to respect the nesting of runs within people. The three steps are the Optcom step (Optcom minus SimpleSum), the denoising step (ME-ICA minus Optcom) and the full-pipeline difference (ME-ICA minus SimpleSum).

| Metric | SimpleSum | Optcom | ME-ICA | Optcom step | Denoising step | Full-pipeline difference |
|---|---|---|---|---|---|---|
| Median tSNR | 70.7 | 66.4 | 113.5 | -6.1%; t(35) = -5.2, p < .001, d_z = -0.86 | +71.0%; t(35) = 20.4, p < 1e-20, d_z = 3.39 | +60.7%; t(35) = 16.9, p < 1e-17, d_z = 2.81 |

#### 3.1.2 Regional weighting follows the susceptibility gradient

Across the 67 regions tested, the first-echo weight ranged from 0.20 in long-T2* cortex to 0.53 in the shortest-T2* territory, while the middle weight ranged from 0.31 to 0.39 (Table S1). The regions weighted most toward the early (short) echo were dropout-prone ventral and orbital areas, including posterior inferior temporal gyrus (T2* 17.0 ms, weights 0.53, 0.31, 0.17) and subcallosal cortex (21.3 ms, 0.47, 0.33, 0.21). The regions weighted most toward the late (long) echo were long-T2* cortex away from the ventricles: insula (63.3 ms, 0.20, 0.37, 0.43), superior frontal gyrus (62.4 ms) and anterior cingulate (61.5 ms). This is what the weighting formula given earlier predicts: where signal still survives at the late echo, that echo receives the most weight because the expected BOLD response amplitude is largest there, and where signal has already decayed, the early echo dominates the weighted average instead.

#### 3.1.3 Regional analysis: tSNR gain is not uniformly distributed

The Optcom step yielded a small and directional change (region-wise median −10%), raising tSNR in the most susceptibility-affected regions (posterior inferior temporal +28%, anterior temporal fusiform +12%) and lowering it across dorsal high-SNR cortex (middle frontal −16%, precentral −14%). Across all regions, the Optcom-step change in median tSNR correlated negatively with T2* (Spearman rho = −0.74, p = 1.1e-12) and with the third-echo coefficient (rho = −0.74, p = 9.1e-13), and positively with the first (rho = +0.69, p = 7.3e-11). Short-T2* regions, where the first echo dominates, were those that gained tSNR under Optcom, while long-T2* cortex lost it. The whole-brain median therefore fell slightly at this step, reflecting a redistribution of temporal stability across the brain (Figure 2A, B, C).

**Figure 2.**
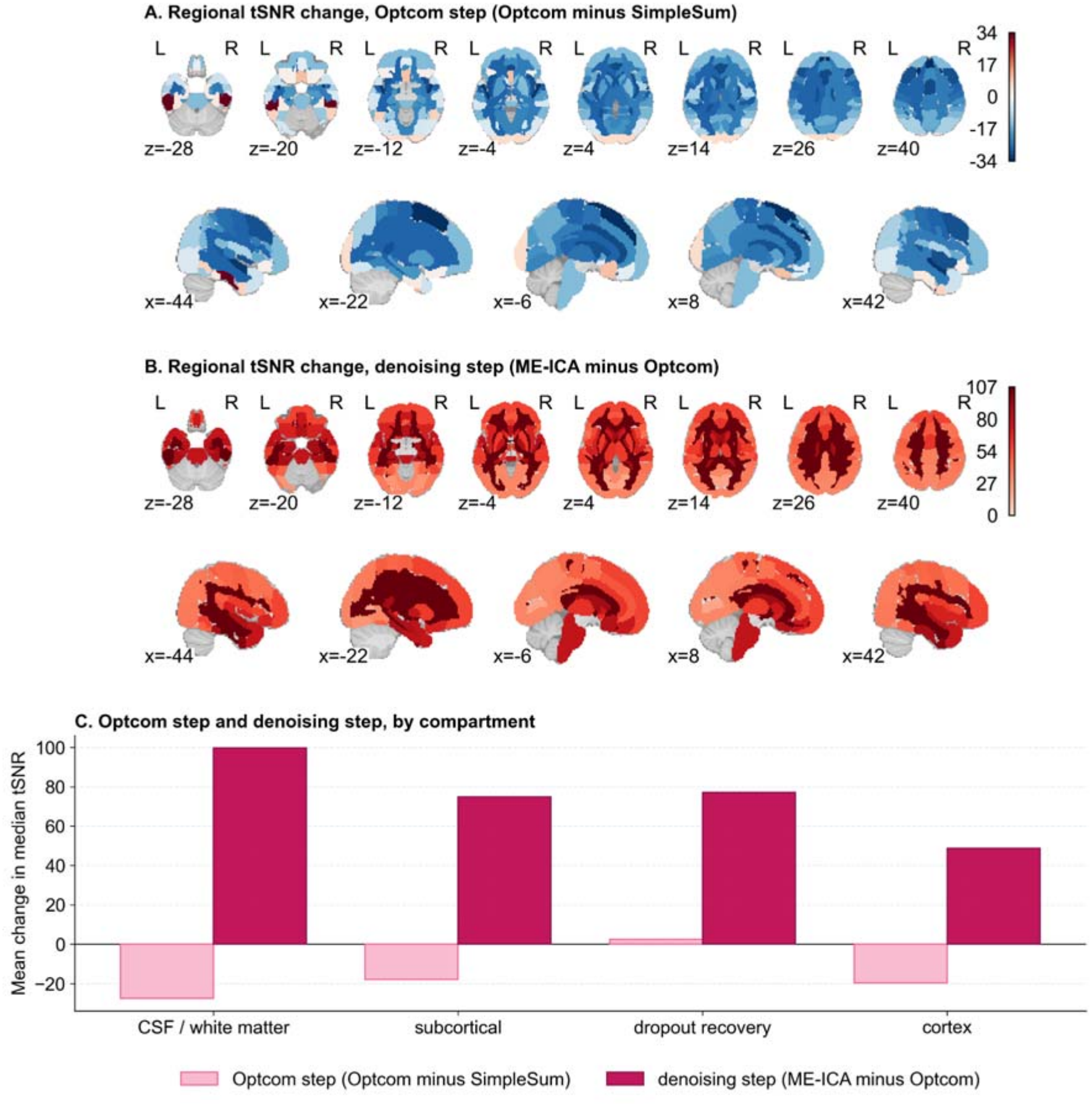
(A) Regional median-tSNR change for the Optcom step (Optcom minus SimpleSum) and (B) the denoising step (ME-ICA minus Optcom), in tSNR units, on axial and sagittal sections of the 67-region combined Harvard-Oxford atlas (diverging scale centered on zero in A; single-hue scale starting at zero in B). (C) Mean regional tSNR change contributed by the Optcom and denoising steps within each compartment (CSF and white matter, subcortical, dropout recovery, cortex); the gain is dominated by the denoising step in every compartment, while the Optcom step lowers tSNR in every compartment except the dropout-recovery regions, where its contribution is near zero.

From SimpleSum to ME-ICA, median tSNR rose in all 67 regions, a brain-wide median increase of 23%, graded along the axis of magnetic susceptibility (Ojemann et al., 1997): the largest gains emerged in dropout-prone ventral and orbital cortex (posterior inferior temporal gyrus +116%, d_z = 2.8; anterior temporal fusiform +109%, d_z = 2.4; subcallosal cortex +86%; anterior parahippocampal gyrus +77%; temporal pole +61%; frontal orbital cortex +49%), whereas well-shimmed dorsal cortex gained little (middle frontal gyrus +6%, lingual gyrus +6%, intracalcarine cortex +0.4%). The two pipeline steps contributed differently. The denoising step drove the magnitude, raising median tSNR in all 67 regions (region-wise median +37%) and largest in the same dropout-prone cortex. Across the 67 regions, the percentage gain from this step did not correlate significantly with Optcom tSNR (Spearman rho = −0.19, p = .12). Pooled by dropout vulnerability, the full-pipeline gain was a median of 61% in ventral, orbital and temporopolar cortex against 15% in the remaining cortex, and deep gray matter followed the same pattern (amygdala and hippocampus +33% to +43%, thalamus and putamen +18% to +21%) (Table 3; Table S1; Figure 2). At the Optcom step, right amygdala tSNR was lower by 15%, as in dorsal cortex (Table 3); its T2* was 44.5 ms, with echo weights of 0.26, 0.38 and 0.36.

**Table 3.** Regional median tSNR across the three pipelines, for representative regions of the 67-region combined Harvard-Oxford atlas spanning the susceptibility gradient. Per-pipeline values are the median voxelwise tSNR averaged over 138 runs. Optcom % is the change of Optcom from SimpleSum, Denoising % of ME-ICA from Optcom and Total % of ME-ICA from SimpleSum. In paired tests across the 36 participants, Holm-corrected over the 67 regions, the full-pipeline increase was significant in every region shown (p < .05) except intracalcarine cortex (p = .64).

| Region | SimpleSum | Optcom | ME-ICA | Optcom % | Denoising % | Total % |
|---|---|---|---|---|---|---|
| *Ventral and dropout-prone cortex* |  |  |  |  |  |  |
| Ant. temporal fusiform | 101 | 112 | 210 | +12 | +87 | +109 |
| Post. inferior temporal | 123 | 158 | 266 | +28 | +69 | +116 |
| Subcallosal cortex | 109 | 119 | 203 | +9 | +70 | +86 |
| Ant. parahippocampal | 110 | 113 | 194 | +3 | +72 | +77 |
| Frontal orbital | 147 | 148 | 219 | +1 | +48 | +49 |
| Temporal pole | 116 | 109 | 187 | -6 | +71 | +61 |
| *Dorsal and well-shimmed cortex* |  |  |  |  |  |  |
| Middle frontal | 180 | 151 | 191 | -16 | +27 | +6 |
| Precentral | 189 | 162 | 209 | -14 | +29 | +10 |
| Lingual | 172 | 149 | 182 | -13 | +22 | +6 |
| Intracalcarine | 161 | 141 | 162 | -13 | +15 | +0.4 |
| *Deep gray matter and non-functional compartments* |  |  |  |  |  |  |
| Amygdala (R) | 154 | 131 | 220 | -15 | +68 | +43 |
| Thalamus (L) | 198 | 172 | 236 | -13 | +37 | +19 |
| Lateral ventricle (L) | 202 | 173 | 265 | -15 | +53 | +31 |
| Cerebral white matter (L) | 279 | 252 | 358 | -10 | +42 | +28 |

### 3.2 Task benchmarks

#### 3.2.1 Whole-brain Face contrast

The Face contrast yielded suprathreshold voxels in all three pipelines (Figure 3A–C). Thresholded at the voxelwise family-wise error rate (p < .05, no extent minimum), SimpleSum retained 18,518 voxels across 31 clusters (peak T = 16.02 at −36, −62, −16); Optcom retained 18,684 across 23 clusters (peak T = 16.95 at −38, −62, −16); and ME-ICA retained 22,916 across 18 clusters (peak T = 16.34 at −38, −60, −16). The largest voxel counts were found in right and left fusiform (1,557–1,674 and 1,285–1,427 voxels) as expected, followed by middle and inferior occipital cortex, lingual gyrus, and right and left cerebellar lobule VI. The statistical map also covered right middle and inferior temporal cortex, right inferior frontal operculum, calcarine cortex and cerebellar Crus I, the last rising from 269 voxels under SimpleSum to 753 under ME-ICA. Clusters are listed in Table S2A and voxel counts for all regions in Table S3A. Small-volume correction over the eight independently defined face-network spheres described in the Methods was significant in every sphere of the network in all three pipelines (Table S4A).

**Figure 3.**
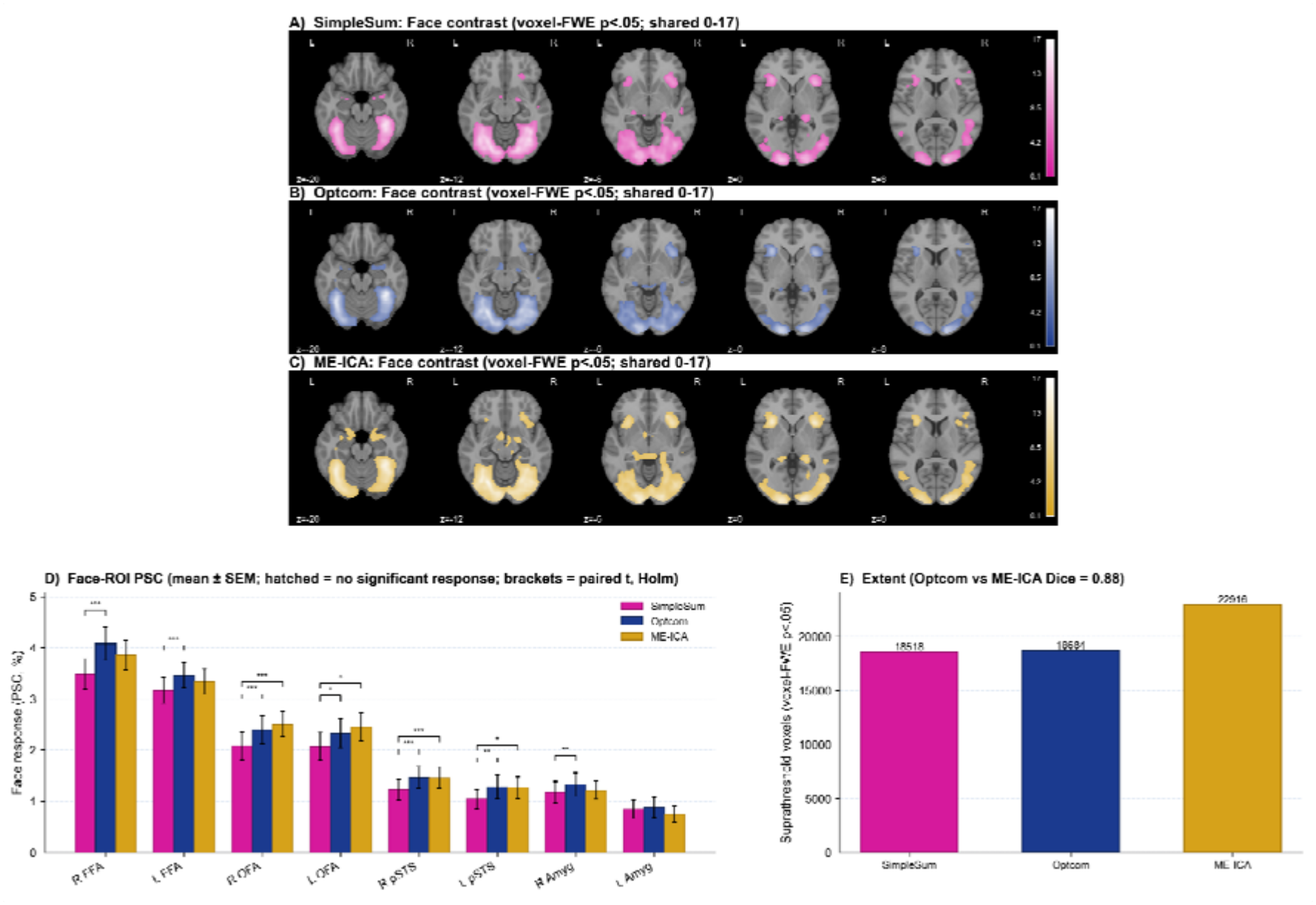
The group Face statistical map is preserved across the three pipelines and extended under ME-ICA, while response amplitude shows selective effects of the Optcom and denoising steps. (A–C) Group-level Face contrast (one-sample *t*-test, *n* = 33; voxel-level *p*FWE < .05, no extent minimum) for SimpleSum, Optcom and ME-ICA, each shown in a single-hue scale on a shared 0–17 range. (D) Face-response amplitude as percent signal change in the eight face-network ROIs, mean ± SEM across participants, for the three pipelines; hatched bars mark responses that did not differ significantly from zero (one-sample *t*-test, *p* < .05, uncorrected), and brackets mark significant between-pipeline differences (paired *t*-tests, Holm-corrected within ROI; * p < .05, ** p < .01, *** p < .001). (E) Suprathreshold extent per pipeline, expressed as the number of voxels surviving voxel-level *p*FWE < .05, with the Optcom–ME-ICA Dice coefficient noted.

ME-ICA extended the corrected map relative to Optcom, adding 22.7% to the voxel count, while the Optcom step added little (Figure 3E). Spatial agreement between pipelines was high and peaked at the denoising step: the Dice coefficient reached 0.856 at the Optcom step, 0.884 at the denoising step and 0.798 for the full-pipeline difference (ME-ICA minus SimpleSum). A conjunction placed 15,779 voxels in all three maps, leaving 1,833 exclusive to SimpleSum, 3,767 to ME-ICA and 147 to Optcom. These extent, overlap and conjunction values describe single group maps and were not tested inferentially.

Voxelwise paired tests between pipelines showed differences mainly at the Optcom step (Figure 5; Table S6A). In the first-level t statistic, 1,232 voxels were higher under Optcom than under SimpleSum (18 clusters; peak T = 11.56 at −24, −92, −18), most of them in two bilateral masses spanning inferior occipital cortex, cerebellar Crus I and the lingual and fusiform gyri, with smaller ones in the right frontal operculum, supplementary motor area and left anterior insula. The reverse comparison retained 258 voxels (17 clusters; peak T = 9.89 at −8, 26, 48), in medial frontal cortex on the left and, on the right, superior temporal gyrus, thalamus and mid-fusiform (38, −52, −10). For percent signal change, 2,218 voxels were higher under Optcom (19 clusters; peak T = 10.20 at −40, −62, −22) and 85 under SimpleSum, among them a 13-voxel cluster at the left amygdala (−24, −2, −12). At the denoising step, 50 voxels had a higher t statistic under ME-ICA than under Optcom (10 clusters; peak T = 6.12 at −32, −90, 20), percent signal change did not differ significantly in any voxel, and none was lower under ME-ICA in either measure.

#### 3.2.2 Face response amplitude (percent signal change)

Response amplitude significantly differed from zero in every face-network region for all pipelines (one-sample tests, all p < .001; Table 4; Figure 3D). Optcom raised response amplitude relative to SimpleSum across cortical regions. The gain reached Holm significance in all six: left and right fusiform (+9.4%, d_z = 0.71; +16.8%, d_z = 1.60), left and right occipital face area (+12.4%, d_z = 0.47; +15.6%, d_z = 0.84) and both posterior superior temporal foci (left +22.5%, d_z = 0.63; right +19.6%, d_z = 1.05). Right amygdala amplitude also rose at this step (+12.7%, d_z = 0.55, Holm p = .010), with no significant change on the left (+3.3%, p = .51).

**Table 4.**
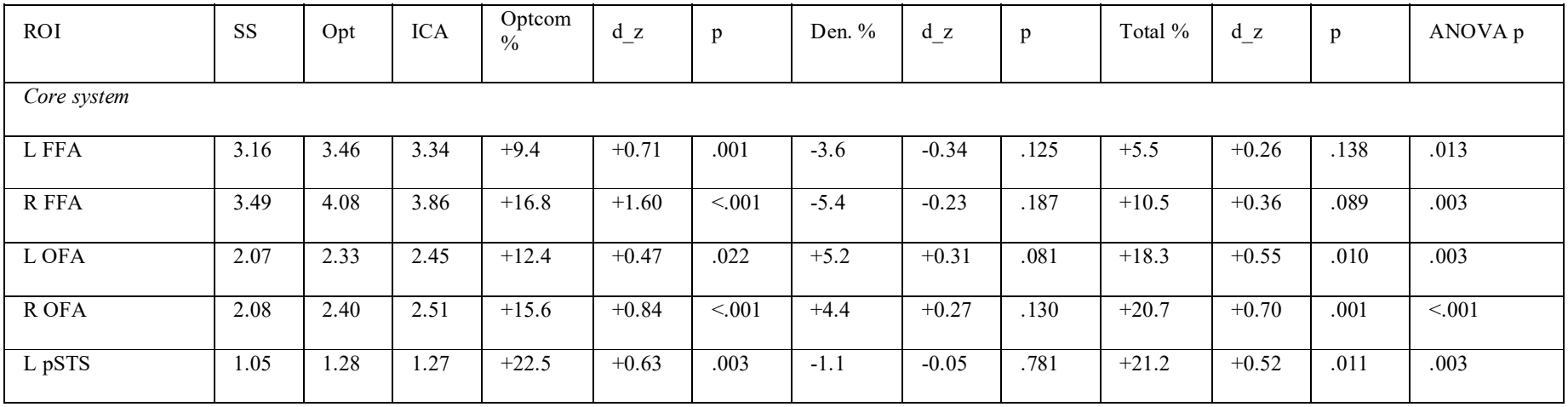
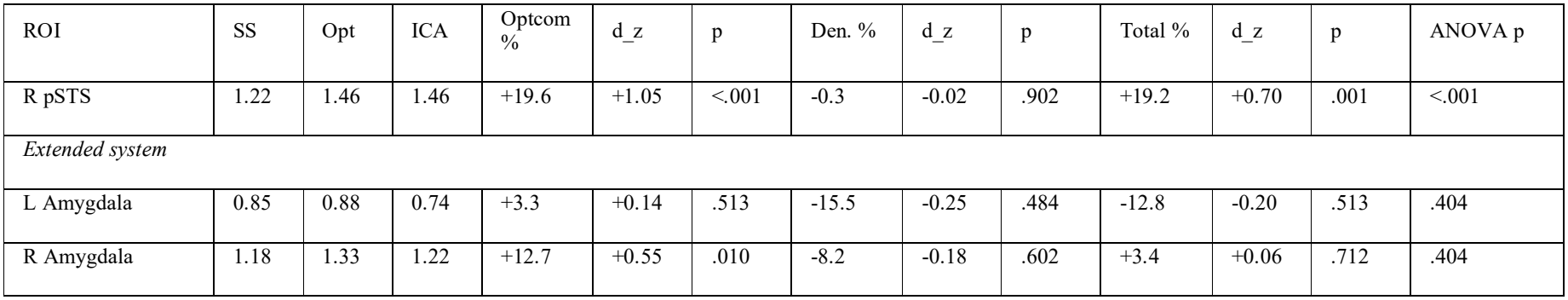
Face-response amplitude as percent signal change across the three pipelines (n = 33). SS = SimpleSum, Opt = Optcom, ICA = ME-ICA. Optcom % = Optcom step (Optcom minus SimpleSum); Den. % = denoising step (ME-ICA minus Optcom); Total = full-pipeline change (ME-ICA minus SimpleSum). All pairwise p values are Holm-adjusted within ROI.

| ROI | SS | Opt | ICA | Optcom % | d_z | p | Den. % | d_z | p | Total % | d_z | p | ANOVA p |
|---|---|---|---|---|---|---|---|---|---|---|---|---|---|
| *Core system* |  |  |  |  |  |  |  |  |  |  |  |  |  |
| L FFA | 3.16 | 3.46 | 3.34 | +9.4 | +0.71 | .001 | -3.6 | -0.34 | .125 | +5.5 | +0.26 | .138 | .013 |
| R FFA | 3.49 | 4.08 | 3.86 | +16.8 | +1.60 | <.001 | -5.4 | -0.23 | .187 | +10.5 | +0.36 | .089 | .003 |
| L OFA | 2.07 | 2.33 | 2.45 | +12.4 | +0.47 | .022 | +5.2 | +0.31 | .081 | +18.3 | +0.55 | .010 | .003 |
| R OFA | 2.08 | 2.40 | 2.51 | +15.6 | +0.84 | <.001 | +4.4 | +0.27 | .130 | +20.7 | +0.70 | .001 | <.001 |
| L pSTS | 1.05 | 1.28 | 1.27 | +22.5 | +0.63 | .003 | -1.1 | -0.05 | .781 | +21.2 | +0.52 | .011 | .003 |
| ROI | SS | Opt | ICA | Optcom % | d_z | p | Den. % | d_z | p | Total % | d_z | p | ANOVA p |
| R pSTS | 1.22 | 1.46 | 1.46 | +19.6 | +1.05 | <.001 | -0.3 | -0.02 | .902 | +19.2 | +0.70 | .001 | <.001 |
| *Extended system* |  |  |  |  |  |  |  |  |  |  |  |  |  |
| L Amygdala | 0.85 | 0.88 | 0.74 | +3.3 | +0.14 | .513 | -15.5 | -0.25 | .484 | -12.8 | -0.20 | .513 | .404 |
| R Amygdala | 1.18 | 1.33 | 1.22 | +12.7 | +0.55 | .010 | -8.2 | -0.18 | .602 | +3.4 | +0.06 | .712 | .404 |

ME-ICA relative to Optcom did not produce a significant change in any face-network region. The largest numerical changes at this step were in the amygdala, where amplitude was lower by 15.5% on the left (d_z = −0.25, Holm p = .48) and by 8.2% on the right (d_z = −0.18, p = .60). Both amygdala spheres survived small-volume correction in every pipeline, and the peak T within each sphere was highest under ME-ICA (left 6.22, 6.36 and 6.92; right 7.53, 7.28 and 8.44 for SimpleSum, Optcom and ME-ICA). At the whole-brain threshold, the number of suprathreshold voxels labeled amygdala was also highest under ME-ICA (left 19, 16 and 88; right 41, 47 and 104). For the full-pipeline difference (ME-ICA minus SimpleSum), amygdala amplitude changed by −12.8% on the left and +3.4% on the right, neither significant.

#### 3.2.3 Whole-brain Motor contrast

The Motor contrast was thresholded the same way as the Face contrast (Figure 4A–C). At the voxelwise family-wise error rate, SimpleSum retained 12,889 voxels across 28 clusters (peak T = 10.94 at −60, −46, 4); Optcom retained 12,565 across 27 clusters (peak T = 10.82 at −60, −46, 4); ME-ICA retained 15,406 across 27 clusters (peak T = 11.58 at −60, −46, 4; Figure 4E). The Dice coefficient between pipelines was 0.782 for the Optcom step, 0.847 for the denoising step and 0.734 for the full-pipeline difference, and a conjunction placed 9,630 voxels in all three maps, with 396 unique to Optcom. Seventy-two regions were common to all three pipelines (73, 78 and 83 individually). Left middle temporal gyrus was the largest in every pipeline (978–1,028 voxels), followed by left middle frontal gyrus (564–651), left cerebellar lobule VI (537–661), bilateral supplementary motor area (499–632) and bilateral precentral gyrus (left, 467–613 and right, 274–462). Left inferior frontal pars triangularis, right mid-cingulate, left fusiform, right postcentral gyrus and left cerebellar Crus I were also significant across all three pipelines. Clusters are listed in Table S2B and voxel counts for all regions in Table S3B.

**Figure 4.**
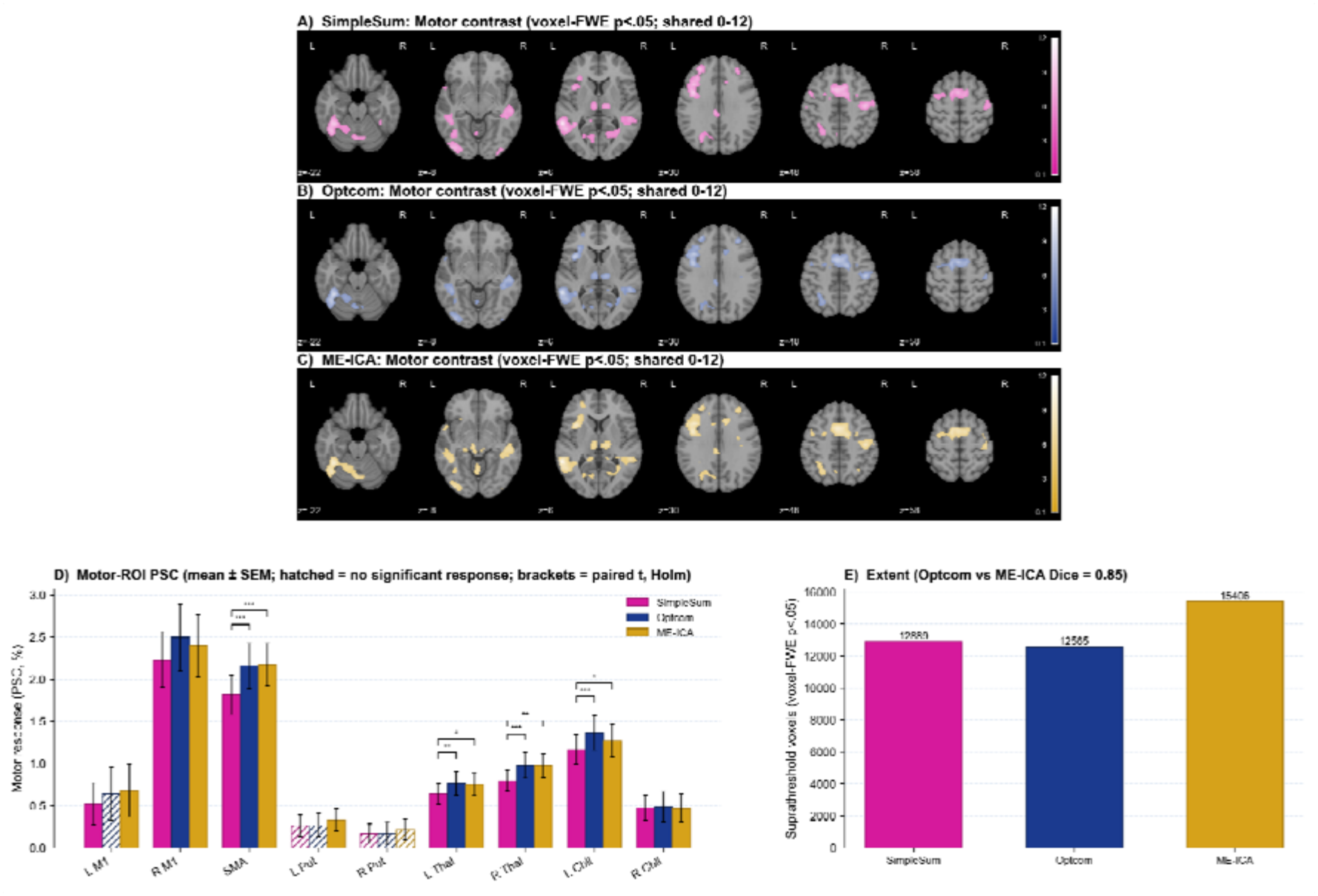
The group Motor statistical map is preserved across the three pipelines and extended under ME-ICA, while response amplitude increases primarily at the Optcom step. (A–C) Group-level Motor contrast (one-sample *t*-test, *n* = 33; voxel-level *p*FWE < .05, no extent minimum) for SimpleSum, Optcom and ME-ICA, each shown in a single-hue scale on a shared 0–12 range. (D) Motor-response amplitude as percent signal change in the nine motor-network ROIs, mean ± SEM across participants, for the three pipelines; hatched bars mark amplitudes that did not differ significantly from zero (one-sample t-test, p < .05, uncorrected), and brackets mark significant between-pipeline differences (paired *t*-tests, Holm-corrected within ROI; * p < .05, ** p < .01, *** p < .001). (E) Suprathreshold extent per pipeline, expressed as the number of voxels surviving voxel-level *p*FWE < .05, with the Optcom–ME-ICA Dice coefficient noted.

Small-volume correction over the nine motor-network spheres confirmed the capture of motor processing in all three pipelines, with significant responses in the right primary motor sphere, the supplementary area, both thalami and both cerebellar lobules (Table S4B). The left primary motor sphere contained no suprathreshold voxels in any pipeline, while the left and right putamen were significant only under ME-ICA.

For the Motor contrast, voxelwise paired tests showed differences at the Optcom step in percent signal change and few in the t statistic (Figure 5; Table S6B). Percent signal change was higher under Optcom than under SimpleSum in 259 voxels (20 clusters; peak T = 8.15 at 10, −4, 50), in the supplementary motor area, postcentral gyrus and thalamus on the right, left inferior parietal cortex, cerebellar Crus I bilaterally and posterior cingulate, with none in the reverse direction. The t statistic was higher under Optcom in 24 voxels (6 clusters; peak T = 6.55 at 6, −88, 0) and under SimpleSum in 10 (one cluster; peak T = 6.67 at −42, −18, −6). At the denoising step, 17 voxels had a higher t statistic under ME-ICA (3 clusters; peak T = 6.37 at 16, 10, 34); percent signal change did not differ significantly in any voxel, and none was lower under ME-ICA.

**Figure 5.**
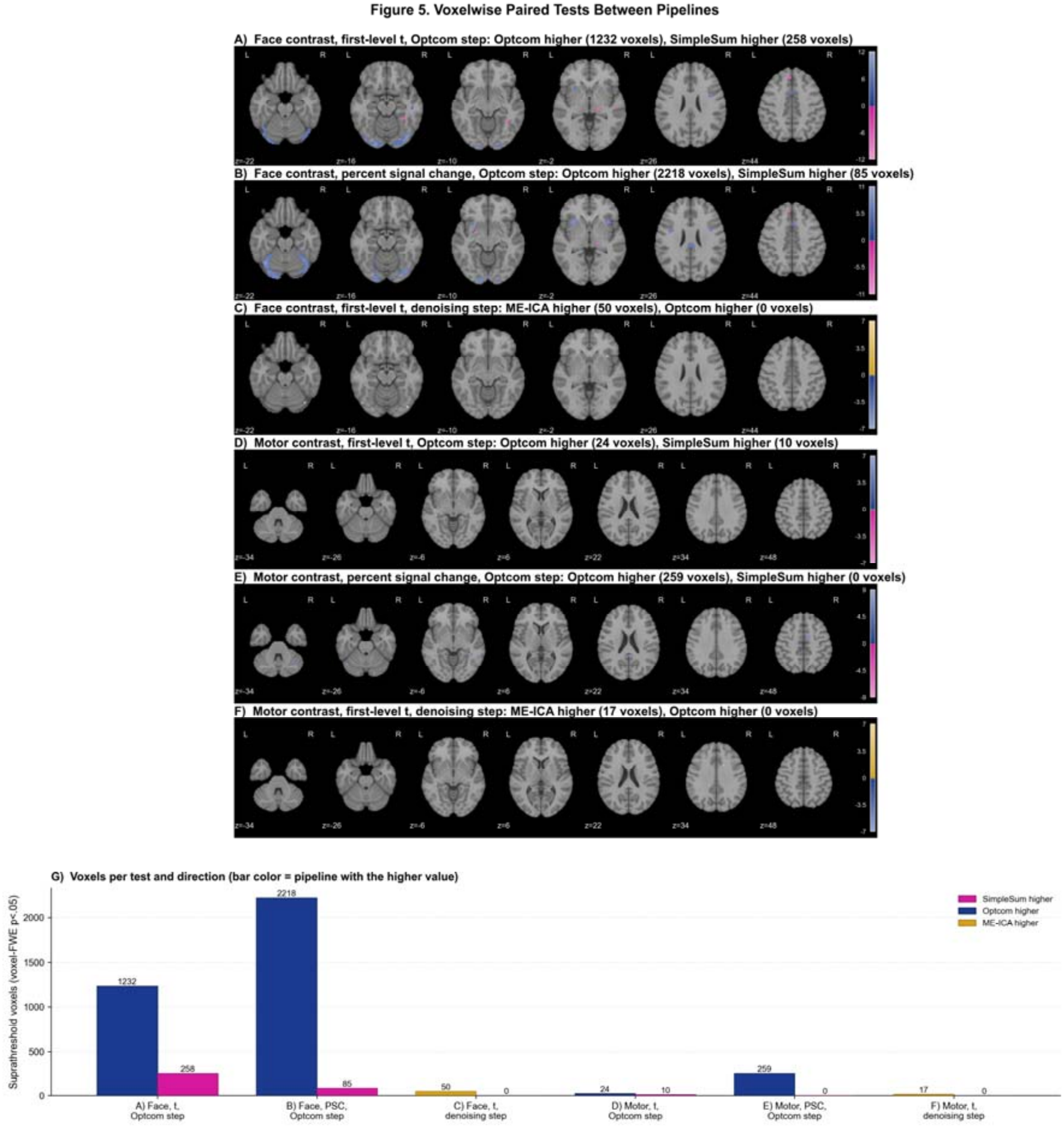
Voxelwise paired tests between pipelines (one-sample t-test on per-participant difference images, n = 33; voxel-level pFWE < .05, no extent minimum). Each row shows one test; colors follow Figures 3 and 4 (SimpleSum, magenta; Optcom, blue; ME-ICA, gold) and mark the pipeline with the higher value. (A–C) Face contrast: first-level t statistic at the Optcom step, percent signal change at the Optcom step, and first-level t statistic at the denoising step. (D–F) Motor contrast, in the same order. (G) Number of suprathreshold voxels per test and direction.

#### 3.2.4 Motor response amplitude (percent signal change)

Response amplitude differed significantly from zero in the following regions: the right primary motor sphere, the supplementary area, both thalami and both cerebellar lobules, in every pipeline. In the left primary motor sphere it was significant under SimpleSum (p = .045) and ME-ICA (p = .035) but not under Optcom (p = .050). Response amplitude in the putamen was not significant under SimpleSum or Optcom, reaching significance only on the left under ME-ICA (p = .018).

Pipeline effects were as follows: Optcom raised response amplitude relative to SimpleSum across significant regions (Table 5; Figure 4D). The supplementary area gained 19.3% (d_z = 1.14, Holm p < .001); the left and right thalamic amplitudes rose by 20.4% and 23.2% (d_z = 0.67 and 0.73; p = .002 and .001) and the left cerebellar sphere by 16.9% (d_z = 0.77, p < .001). The right primary motor sphere gained 12.0%, which did not reach Holm significance (d_z = 0.39, p = .099). ME-ICA relative to Optcom did not produce a significant change in any motor ROI.

**Table 5.** Motor response amplitude as percent signal change across the three pipelines (n = 33). SS = SimpleSum, Opt = Optcom, ICA = ME-ICA. Optcom % = Optcom step (Optcom minus SimpleSum); Den. % = denoising step (ME-ICA minus Optcom); Total = full-pipeline change (ME-ICA minus SimpleSum). Regions are split by whether a significant response amplitude was present under SimpleSum. Proportional change in the lower block is unstable because the denominator approaches zero and is shown for completeness only. All pairwise p values are Holm-adjusted within ROI.

| ROI | SS | Opt | ICA | Optcom % | d_z | p | Den. % | d_z | p | Total % | d_z | p | ANOVA p |
|---|---|---|---|---|---|---|---|---|---|---|---|---|---|
| *Significant under SimpleSum* |  |  |  |  |  |  |  |  |  |  |  |  |  |
| R M1 | 2.23 | 2.49 | 2.40 | +12.0 | +0.39 | .099 | -3.8 | -0.25 | .233 | +7.7 | +0.28 | .233 | .155 |
| SMA | 1.81 | 2.16 | 2.17 | +19.3 | +1.14 | <.001 | +0.6 | +0.04 | .801 | +19.9 | +0.98 | <.001 | <.001 |
| L Thalamus | 0.64 | 0.77 | 0.75 | +20.4 | +0.67 | .002 | -2.1 | -0.07 | .700 | +17.9 | +0.41 | .047 | .027 |
| R Thalamus | 0.79 | 0.98 | 0.97 | +23.2 | +0.73 | .001 | -0.5 | -0.03 | .885 | +22.6 | +0.61 | .003 | <.001 |
| L Cerebellum | 1.17 | 1.36 | 1.27 | +16.9 | +0.77 | <.001 | -6.6 | -0.30 | .094 | +9.2 | +0.43 | .036 | .003 |
| R Cerebellum | 0.48 | 0.49 | 0.47 | +2.4 | +0.05 | 1.000 | -3.4 | -0.06 | 1.000 | -1.1 | -0.02 | 1.000 | .931 |
| L M1 | 0.52 | 0.64 | 0.68 | +23.4 | +0.26 | .283 | +5.3 | +0.12 | .499 | +29.9 | +0.35 | .152 | .297 |
| *Not significant under SimpleSum* |  |  |  |  |  |  |  |  |  |  |  |  |  |
| L Putamen | 0.26 | 0.27 | 0.33 | +2.0 | +0.04 | .839 | +23.4 | +0.26 | .387 | +25.8 | +0.27 | .387 | .425 |
| R Putamen | 0.17 | 0.17 | 0.22 | +3.8 | +0.06 | .730 | +25.9 | +0.21 | .545 | +30.7 | +0.24 | .545 | .454 |

#### 3.2.5 Face and Motor contrasts – response amplitude comparison

Optcom raised response amplitude by 16.5% in Motor (t(32) = 3.98, p < .001) and by 14.0% in Face (t(32) = 7.82, p < .001); the change in each region is given in Table 6. The 2.5 percentage-point difference between networks was not significant (t(32) = 0.61, p = .55) when each participant’s change was referenced to the group-mean SimpleSum response amplitude, as described in the Methods, nor when it was referenced to each participant’s own (p = .065). ME-ICA relative to Optcom did not change amplitude significantly in either network, at −2.2% for Face (t(32) = −0.91, p = .37) and −2.0% for Motor (p = .48); the 0.3-point between-network difference was not significant (t(32) = 0.08, p = .94). Across participants, the tSNR difference at the Optcom step was unrelated to the response amplitude change for Face (rho = 0.00, p > .99), while for Motor a larger tSNR decrease accompanied a larger amplitude gain (rho = −0.41, p = .019). At the denoising step, the tSNR gain was unrelated to the amplitude change in either network (Face rho = 0.00, p > .99; Motor rho = 0.03, p = .87). The between-participant standard deviation of response amplitude, compared descriptively, was lower under ME-ICA than under Optcom in all 17 regions (median −7.5% for Face, −5.2% for Motor), with the smallest difference in left occipital face area (−0.4%). The largest reductions were in the amygdala (left −19.2%, right −22.4%): on the right, mean response amplitude changed from 1.33 to 1.22 and the standard deviation from 1.30 to 1.01, so that the one-sample t rose from 5.85 to 6.92.

**Table 6.** Percent change in response amplitude at the Optcom step and at the denoising step for each region, Motor at left and Face at right. Full statistics are in Tables 4 and 5.

| Region | Optcom % | Den. % | Region | Optcom % | Den. % |
|---|---|---|---|---|---|
| R M1 | +12.0 | -3.8 | L FFA | +9.4 | -3.6 |
| SMA | +19.3 | +0.6 | R FFA | +16.8 | -5.4 |
| L Thalamus | +20.4 | -2.1 | L OFA | +12.4 | +5.2 |
| R Thalamus | +23.2 | -0.5 | R OFA | +15.6 | +4.4 |
| L Cerebellum | +16.9 | -6.6 | L pSTS | +22.5 | -1.1 |
| R Cerebellum | +2.4 | -3.4 | R pSTS | +19.6 | -0.3 |
| L M1 | +23.4 | +5.3 | L Amygdala | +3.3 | -15.5 |
|  |  |  | R Amygdala | +12.7 | -8.2 |

## 4 Discussion

Multi-echo fMRI can confer significant advantages to task fMRI, as it recovers BOLD signal in dropout-prone regions and increases SNR (Kundu et al., 2017; Lynch et al., 2020; Posse, 2012). However, the approach has yet to be widely adopted in task-based fMRI, with barriers including: 1) selecting a method of echo combination during preprocessing and 2) deciding whether a denoising process should follow. As BOLD effects can be small, any data treatment warrants careful scrutiny to guard against signal loss (Caballero-Gaudes & Reynolds, 2017). In this study, we examined the effects of three preprocessing pipelines on multi-echo data: one that simply sums echoes; one that combines them by weighted averaging; and one that adds an ICA denoising module to the latter, to establish what each step gives and takes with respect to different features of the data. BOLD sensitivity depends on both timeseries stability and response amplitude. We thus characterized the effects of different pipelines on tSNR, task response amplitude and on group statistical maps, the measures most relevant to an end-user. We tested two well-known effects present in our dataset: face and motor processing.

### 4.1 Weighted averaging and temporal noise

Weighted averaging produced a small but significant decrease in median whole-brain tSNR compared to simple summation. Importantly, the effect varied across regions: tSNR increased in several short-T2*, susceptibility-prone regions. Across 67 regions, the change in tSNR was associated with T2* and the weight assigned to the third echo. These associations are consistent with regional differences in how weighting alters the contribution of individual echoes to the combined signal and its temporal variance. A drop in tSNR at this step does not imply reduced BOLD sensitivity, as weights are set to maximize response amplitude (Posse et al., 1999); in a previous study, weights that include the temporal noise of each echo were reported to raise tSNR over simple summation in a Stroop task (Fazal et al., 2023).

### 4.2 ICA denoising and temporal noise

ICA denoising produced a large gain in tSNR across all 67 regions tested. A gain of this kind over optimal combination alone has also been reported in resting-state data (Wang et al., 2026). Caution is warranted however because ICA denoising is data-driven. The process classifies components by their echo-time dependence, keeping those whose percent signal change scales with TE as BOLD, and rejecting those whose behavior fits non-BOLD sources (Kundu et al., 2012, 2017). But the classifier is blind to whether a component covaries with the task. Some phenomena that covary with a physiological or motion parameter, such as fear or pain, run the risk of losing true effects that are tagged as “non-BOLD” components. The face processing and motor contrasts are strong and robust, but a weaker or more physiologically entangled effect offers the classifier more opportunity to discard task-correlated variance. A recent study reported that standard ICA denoising can remove a genuine response depending on the seed used to initialize the decomposition (Tahayori et al., 2025). In resting-state data, ICA denoising removed spatially focal, non-BOLD artifacts but left brain-wide respiration-related signal (Power et al., 2018). A broad benchmark spanning task and resting-state, single- and multi-echo data found that pipelines relying on ICA alone were insufficient in motion correction and in the spatial specificity of the resulting maps, whereas those incorporating physiological nuisance regressors performed well, which highlights the need for the latter over and above the removal of ICA-tagged components (Zhai et al., 2026).

### 4.3 Response amplitude

The face processing response is a robust, replicable effect that can act as a reliable sanity check. The motor contrast served as an additional, distinct control benchmark, being a canonical effect. Response amplitude was significant in every region of the canonical face network under every pipeline. Weighted averaging relative to simple summation significantly increased response amplitude in bilateral fusiform cortex, bilateral occipital face area, bilateral posterior superior temporal sulcus and the right amygdala. In the motor network, it raised response amplitude significantly in supplementary motor area, thalamus bilaterally and left cerebellum, with a gain in right primary motor cortex that did not survive correction. ICA denoising relative to weighted averaging did not significantly change amplitude in any region of the face network, nor in any region in the motor network. The two benchmarks agree on the aggregate change: weighted averaging increased mean response amplitude by a comparable amount in both networks. Within each network, the gain was significant in some regions (seven of eight for face processing, four of nine for motor processing). This regional variation in two distinct, but canonical benchmarks highlights the conclusion that no one-size-fits-all solution yet exists with respect to specific preprocessing choices for multi-echo fMRI and that differences across choices for well-known effects remain small.

### 4.4 Group statistical maps

In the group statistical map, the face processing contrast recruited the fusiform and inferior occipital gyri and the posterior superior temporal sulcus, core regions of the face-processing system, and the amygdala as part of its extended network (Grill-Spector et al., 2017; Haxby et al., 2000; Kanwisher et al., 1997). The motor contrast recruited precentral and postcentral gyri and the supplementary motor area, along with the thalamus and cerebellum, in every pipeline. The face processing map’s extent increased slightly with weighted averaging, whereas the motor map’s extent decreased slightly; ICA denoising then increased both, beyond their extent under simple summation. Tested voxelwise between pipelines, the effect of weighted averaging was located mainly in occipital and fusiform cortex for face processing, in both the first-level statistic and response amplitude; ICA denoising altered the former in few voxels and the latter in none. Between-pipeline agreement was higher in face than in motor processing. The full canonical face network and the motor regions with significant amplitude in all three pipelines survived small-volume correction under every pipeline, suggesting that for robust task effects, pipeline choices differ in degree, not in quality.

### 4.5 How noise and amplitude combine at the group level

Among the regions where weighted averaging increased response amplitude was the right amygdala. Its tSNR nonetheless fell at that step, as in dorsal cortex, so the response amplitude increase there occurred without a rise in temporal stability. This pattern is expected where the second and third echoes are weighted above the first, as was the case in this region: percent signal change is larger in the later echoes that exhibit lower SNR. ICA denoising improved timeseries stability and increased corrected extent in both benchmarks, while mean response amplitude did not change significantly in either network. The size of the ICA denoising effect differed by measure: whole-brain median tSNR showed the largest increase, and the number of suprathreshold voxels a smaller one in both benchmarks, whereas response amplitude did not change significantly at the denoising step in any of the 17 regions tested. A lower between-participant standard deviation of response amplitude on denoised data, seen in all 17 regions and largest in the amygdala, is consistent with this pattern, since a group statistic increases when inter-individual variability decreases while the mean stays the same. In the face processing map, both amygdala spheres survived small-volume correction in all three pipelines but amygdala response amplitude was numerically lower at the denoising step, without reaching significance, and the peak statistic and the number of suprathreshold amygdala voxels were highest on denoised data. Across participants, the tSNR difference at the weighted averaging step was unrelated to response amplitude change for face processing, while for motor processing, a larger tSNR decrease accompanied a larger amplitude gain. At the denoising step, the tSNR gain was unrelated to amplitude change in either network. In population receptive field mapping, tSNR rose modestly with optimal combination and further with ICA denoising, while model fit improved only with the latter (Steel et al., 2022).

### 4.6 Relation to previous multi-echo comparisons

Our study sits within a broader literature showing that both acquisition parameter and preprocessing choices impact inference in fMRI studies. Preprocessing choices have previously been shown to alter both the size and location of reported effects, enough that the same dataset analyzed with separate pipelines can reach opposing conclusions (Botvinik-Nezer et al., 2020; Carp, 2012), or that software packages can shift task results (Bowring et al., 2019), or that a chosen sequence of curating steps can reintroduce artifact into data (Lindquist et al., 2019). An evaluation across block, rapid event-related and cardiac-gated designs found ICA denoising to outperform single-echo and optimally combined alternatives in every scenario. However, even with ICA denoising, fewer than half of individual events were detected in the rapid event-related protocols (Gonzalez-Castillo et al., 2016). This result identifies a remaining limitation in single-trial detectability, rather than evidence that ICA denoising removed undetected responses. In a finger-tapping task, tSNR, mean t-scores and extent rose from single echo to weighted multi-echo combination to ICA denoising, though peak values did not differ (Cohen et al., 2018). In finger-tapping and emotion-processing tasks, T2*-weighted combination raised tSNR over the middle echo, while percent signal change and t-values stayed similar (Heunis et al., 2021). With weights based on temporal noise and echo time, the combined series in a visuomotor task showed higher tSNR, t-values and extent than the middle echo, with percent signal change somewhat lower than that same reference (Kovářová et al., 2022). During hand grasp with amplified task-correlated head motion, ICA denoising separated its effects from BOLD signal better than either a single-echo model or optimal combination alone. Relative to the single echo, t-statistics in motor regions rose with optimal combination and with ICA denoising (Reddy et al., 2024). These studies took a single echo as reference, whereas the present comparison starts from simple summation.

A comparison of an optimized single-echo acquisition against multi-echo during a reading task found the single-echo scheme to hold the advantage in statistical power, with multi-echo superior for single-subject test-retest in reliability (Giubergia et al., 2025). One study compared single- and multi-echo acquisitions, each with and without multi-band, during semantic retrieval, finding ventral anterior temporal responses under every protocol (Halai et al., 2025). Multi-echo raised response magnitude in regions affected by signal loss and lowered it in more central ones such as the medial temporal lobe, underlining the value of such sequences for susceptibility-prone cortex. In single-echo data, a recent study comparing twelve denoising pipelines across four paradigms found that tasks with the strongest responses were the least sensitive to pipeline choice, which altered spatial extent of suprathreshold clusters more than mean statistical values (Uppal et al., 2026), in line with findings here on robust, well-known task effects withstanding pipeline choices.

### 4.7 Scope

Task studies that adopt multi-echo have clustered in domains where the signal of interest sits in susceptibility-prone or deep tissue such as mentalizing and the default network (DuPre et al., 2016; Lombardo et al., 2016), and semantic retrieval in the ventral anterior temporal lobe (Halai et al., 2025). Results found here on two select, well-known phenomena (face and motor processing), may not translate to other research questions, where effect localization, or perhaps even task operationalization are not as well-established. For effects of interest that are weak, rapid event-related, distributed, naturalistic, multivariate, connectivity or single-trial effects (Grall & Finn, 2022), ICA denoising could have the most significant effect on the BOLD response, whether through helpful noise removal or via the accidental removal of stimulus-correlated variance (Tahayori et al., 2025). Our comparison does not establish which pipeline best recovers individual events in rapid event-related designs. And where the effect of interest has no established localization against which its recovery could be checked, as in high-level cognition, model-based designs or more exploratory questions, no benchmark of the present kind can establish that the chosen pipeline has left it intact.

The two benchmarks were chosen because their expected responses are established, which gives each pipeline a reference against which its output can be judged. That reference has a limit: the face network was charted with earlier acquisitions, including positron emission tomography and fMRI at a single echo time (Kanwisher et al., 1997; Müller et al., 2018), so agreement with it measures consistency with previous imaging findings. The predefined spheres sampled part of that network; suprathreshold voxels and differences between pipelines also fell outside them, including left anterior insula and frontal cortex, where the same meta-analysis reports convergence. The present data contain no single-echo comparison and cannot show whether the reference itself depends on the acquisition. Contrasts with subtler or less established effects were not used as benchmarks, because without an agreed reference a difference between pipelines cannot be read as a gain or a loss.

### 4.8 Practical implications

The present findings describe a conditional view with regards to the pipelines tested. Which pipeline best serves a given task study depends on what that study needs to measure. Where the quantity of interest is response amplitude, pipeline effects should be evaluated in target regions. Taken together, these results argue for matching pipeline choice to an effect of interest’s composite features and predicted localization. For a well validated response in susceptibility-prone cortex, weighted averaging raises tSNR in several short-T2* regions and ICA denoising improves temporal stability and increases corrected spatial extent, while canonical effects remain detectable and response amplitude changes selectively. The present benchmarks do not establish a preferred pipeline for faster or novel effects. In those settings, comparison with the weighted-average, non-denoised series can reveal how ICA denoising changes the estimated response, although neither series supplies ground truth. Any divergence should be examined in relation to the effect of interest rather than interpreted automatically as improvement or loss.

## Acknowledgments

This study was supported by the MRI Platform, neuro @campusbiotech, Geneva, Switzerland, co-founded and supported by Ecole Polytechnique Fédérale de Lausanne (EPFL), University of Geneva (UNIGE), and Geneva University Hospitals (HUG).

## Data and Code Availability

The analysis scripts are available at https://github.com/LLouedKhen/Multi-echo-preprocessing-pipeline-comparison. The imaging data are not publicly available because the anatomical images have not been defaced and therefore remain identifiable. Requests from qualified researchers can be addressed to the corresponding author and require a formal sharing agreement between institutions together with a project outline.

## Author Contributions

LLK: Conceptualization, Methodology, Software, Formal analysis, Investigation, Data curation, Visualization, Writing – original draft, Funding acquisition. BG: Conceptualization, Methodology, Software, Investigation, Writing – review & editing. AL: Conceptualization, Methodology, Writing – review & editing.

## Declaration of Generative AI Use

Claude (Anthropic) was used to assist with editing the text and revising analysis code; the authors reviewed all content and take full responsibility for it.

