## Supplementary for "Distinct contributions of weighted averaging and ICA denoising to timeseries stability and task sensitivity in multi-echo fMRI"

Table S1. T2*, echo weights and median tSNR for all 67 regions of the combined Harvard-Oxford atlas, in atlas order. T2* and the normalized weights of echoes 1 to 3 are regional means averaged over runs (138 runs; 136 for the left and right accumbens). tSNR values are the median voxelwise tSNR averaged over 138 runs. Optcom % is the change of Optcom from SimpleSum, Denoising % of ME-ICA from Optcom and Total % of ME-ICA from SimpleSum.

| Region | T2* (ms) | Weight echo 1 | Weight echo 2 | Weight echo 3 | tSNR SimpleSum | tSNR Optcom | tSNR ME-ICA | Optcom % | Denoising % | Total % |
| --- | --- | --- | --- | --- | --- | --- | --- | --- | --- | --- |
| Frontal Pole | 53.5 | 0.25 | 0.37 | 0.38 | 132 | 117 | 174 | -11 | +48 | +32 |
| Insular Cortex | 63.3 | 0.20 | 0.37 | 0.43 | 202 | 172 | 243 | -15 | +41 | +21 |
| Superior Frontal Gyrus | 62.4 | 0.20 | 0.37 | 0.43 | 188 | 154 | 211 | -18 | +37 | +12 |
| Middle Frontal Gyrus | 58.1 | 0.21 | 0.37 | 0.42 | 180 | 151 | 191 | -16 | +27 | +6 |
| Inferior Frontal Gyrus, pars triangularis | 53.8 | 0.22 | 0.38 | 0.41 | 162 | 144 | 191 | -11 | +33 | +18 |
| Inferior Frontal Gyrus, pars opercularis | 58.3 | 0.21 | 0.37 | 0.42 | 177 | 154 | 194 | -13 | +26 | +9 |
| Precentral Gyrus | 54.5 | 0.21 | 0.37 | 0.41 | 189 | 162 | 209 | -14 | +29 | +10 |
| Temporal Pole | 41.1 | 0.28 | 0.37 | 0.35 | 116 | 109 | 187 | -6 | +71 | +61 |
| Superior Temporal Gyrus, anterior division | 54.7 | 0.23 | 0.38 | 0.40 | 201 | 173 | 247 | -14 | +43 | +23 |
| Superior Temporal Gyrus, posterior division | 50.1 | 0.24 | 0.38 | 0.38 | 199 | 180 | 240 | -9 | +33 | +20 |
| Middle Temporal Gyrus, anterior division | 45.0 | 0.26 | 0.38 | 0.36 | 178 | 167 | 250 | -6 | +50 | +40 |
| Middle Temporal Gyrus, posterior division | 42.5 | 0.28 | 0.37 | 0.34 | 177 | 171 | 232 | -3 | +36 | +31 |
| Middle Temporal Gyrus, temporooccipital part | 49.3 | 0.24 | 0.38 | 0.38 | 188 | 172 | 214 | -8 | +24 | +14 |
| Inferior Temporal Gyrus, anterior division | 34.2 | 0.33 | 0.37 | 0.30 | 114 | 121 | 221 | +7 | +82 | +94 |
| Inferior Temporal Gyrus, posterior division | 17.0 | 0.53 | 0.31 | 0.17 | 123 | 158 | 266 | +28 | +69 | +116 |
| Inferior Temporal Gyrus, temporooccipital part | 39.9 | 0.33 | 0.36 | 0.31 | 156 | 164 | 221 | +5 | +35 | +42 |
| Postcentral Gyrus | 53.7 | 0.22 | 0.37 | 0.41 | 182 | 157 | 201 | -14 | +29 | +11 |
| Superior Parietal Lobule | 54.1 | 0.21 | 0.37 | 0.41 | 176 | 154 | 202 | -12 | +31 | +15 |
| Supramarginal Gyrus, anterior division | 53.1 | 0.22 | 0.38 | 0.40 | 180 | 159 | 197 | -12 | +24 | +9 |
| Supramarginal Gyrus, posterior division | 52.7 | 0.22 | 0.38 | 0.40 | 175 | 157 | 196 | -10 | +25 | +12 |
| Angular Gyrus | 53.0 | 0.22 | 0.38 | 0.41 | 172 | 157 | 195 | -9 | +24 | +13 |
| Lateral Occipital Cortex, superior division | 52.8 | 0.22 | 0.38 | 0.40 | 149 | 138 | 175 | -7 | +27 | +17 |
| Lateral Occipital Cortex, inferior division | 49.6 | 0.24 | 0.38 | 0.38 | 170 | 166 | 203 | -3 | +23 | +19 |
| Intracalcarine Cortex | 52.3 | 0.22 | 0.38 | 0.40 | 161 | 141 | 162 | -13 | +15 | +0.4 |
| Frontal Medial Cortex | 33.3 | 0.35 | 0.36 | 0.30 | 113 | 110 | 186 | -3 | +69 | +64 |
| Juxtapositional Lobule Cortex (formerly Supplementary Motor Cortex) | 59.1 | 0.20 | 0.37 | 0.43 | 181 | 156 | 196 | -14 | +26 | +8 |
| Subcallosal Cortex | 21.3 | 0.47 | 0.33 | 0.21 | 109 | 119 | 203 | +9 | +70 | +86 |
| Paracingulate Gyrus | 58.9 | 0.21 | 0.37 | 0.42 | 178 | 157 | 207 | -12 | +32 | +16 |
| Cingulate Gyrus, anterior division | 61.5 | 0.20 | 0.37 | 0.42 | 190 | 159 | 221 | -16 | +39 | +17 |
| Cingulate Gyrus, posterior division | 55.2 | 0.22 | 0.38 | 0.41 | 181 | 158 | 194 | -13 | +23 | +7 |
| Precuneous Cortex | 54.0 | 0.22 | 0.38 | 0.41 | 162 | 145 | 178 | -10 | +23 | +10 |
| Cuneal Cortex | 53.0 | 0.22 | 0.38 | 0.41 | 161 | 142 | 173 | -12 | +22 | +8 |
| Frontal Orbital Cortex | 41.2 | 0.32 | 0.36 | 0.32 | 147 | 148 | 219 | +1 | +48 | +49 |
| Parahippocampal Gyrus, anterior division | 30.3 | 0.35 | 0.37 | 0.29 | 110 | 113 | 194 | +3 | +72 | +77 |
| Parahippocampal Gyrus, posterior division | 54.8 | 0.23 | 0.38 | 0.40 | 168 | 148 | 235 | -12 | +59 | +40 |
| Lingual Gyrus | 52.1 | 0.22 | 0.38 | 0.40 | 172 | 149 | 182 | -13 | +22 | +6 |
| Temporal Fusiform Cortex, anterior division | 37.8 | 0.30 | 0.37 | 0.32 | 101 | 112 | 210 | +12 | +87 | +109 |
| Temporal Fusiform Cortex, posterior division | 36.5 | 0.34 | 0.36 | 0.31 | 164 | 168 | 257 | +2 | +53 | +56 |
| Temporal Occipital Fusiform Cortex | 51.8 | 0.23 | 0.38 | 0.39 | 200 | 187 | 233 | -6 | +25 | +17 |
| Occipital Fusiform Gyrus | 52.1 | 0.23 | 0.38 | 0.40 | 171 | 164 | 192 | -4 | +17 | +12 |
| Frontal Opercular Cortex | 58.0 | 0.21 | 0.37 | 0.42 | 193 | 176 | 231 | -9 | +32 | +20 |
| Central Opercular Cortex | 56.6 | 0.21 | 0.38 | 0.41 | 188 | 177 | 238 | -6 | +34 | +27 |
| Parietal Opercular Cortex | 53.6 | 0.22 | 0.38 | 0.41 | 194 | 179 | 227 | -8 | +27 | +17 |
| Planum Polare | 61.1 | 0.21 | 0.37 | 0.42 | 158 | 125 | 211 | -21 | +69 | +34 |
| Heschl's Gyrus (includes H1 and H2) | 54.8 | 0.21 | 0.38 | 0.41 | 159 | 135 | 207 | -15 | +54 | +31 |
| Planum Temporale | 51.2 | 0.23 | 0.38 | 0.40 | 169 | 141 | 193 | -17 | +37 | +14 |
| Supracalcarine Cortex | 53.7 | 0.22 | 0.38 | 0.41 | 148 | 132 | 154 | -11 | +16 | +4 |
| Occipital Pole | 46.7 | 0.25 | 0.38 | 0.37 | 124 | 130 | 163 | +5 | +26 | +32 |
| Left Cerebral White Matter | 52.3 | 0.22 | 0.38 | 0.40 | 279 | 252 | 358 | -10 | +42 | +28 |
| Left Lateral Ventricle | 102.4 | 0.23 | 0.34 | 0.43 | 202 | 173 | 265 | -15 | +53 | +31 |
| Left Thalamus | 48.3 | 0.23 | 0.38 | 0.39 | 198 | 172 | 236 | -13 | +37 | +19 |
| Left Caudate | 51.1 | 0.23 | 0.37 | 0.40 | 195 | 177 | 252 | -9 | +42 | +29 |
| Left Putamen | 42.2 | 0.25 | 0.38 | 0.37 | 222 | 203 | 262 | -9 | +30 | +18 |
| Left Pallidum | 28.1 | 0.32 | 0.39 | 0.29 | 225 | 206 | 285 | -8 | +38 | +27 |
| Brain-Stem | 56.6 | 0.22 | 0.37 | 0.41 | 123 | 108 | 188 | -12 | +73 | +52 |
| Left Hippocampus | 49.2 | 0.24 | 0.38 | 0.38 | 202 | 182 | 269 | -10 | +48 | +33 |
| Left Amygdala | 43.3 | 0.26 | 0.38 | 0.36 | 161 | 141 | 221 | -13 | +57 | +37 |
| Left Accumbens | 32.8 | 0.32 | 0.38 | 0.31 | 199 | 196 | 261 | -2 | +33 | +31 |
| Right Cerebral White Matter | 52.1 | 0.22 | 0.38 | 0.40 | 279 | 255 | 362 | -9 | +42 | +30 |
| Right Lateral Ventricle | 103.5 | 0.23 | 0.34 | 0.43 | 206 | 176 | 270 | -14 | +53 | +31 |
| Right Thalamus | 47.9 | 0.23 | 0.38 | 0.39 | 195 | 170 | 230 | -13 | +35 | +18 |
| Right Caudate | 53.0 | 0.23 | 0.37 | 0.40 | 198 | 180 | 254 | -9 | +42 | +29 |
| Right Putamen | 41.7 | 0.25 | 0.38 | 0.36 | 219 | 205 | 266 | -7 | +30 | +21 |
| Right Pallidum | 28.1 | 0.32 | 0.38 | 0.30 | 228 | 213 | 301 | -7 | +41 | +32 |
| Right Hippocampus | 50.7 | 0.23 | 0.38 | 0.39 | 197 | 178 | 267 | -10 | +50 | +36 |
| Right Amygdala | 44.5 | 0.26 | 0.38 | 0.36 | 154 | 131 | 220 | -15 | +68 | +43 |
| Right Accumbens | 34.7 | 0.31 | 0.38 | 0.32 | 205 | 189 | 261 | -7 | +38 | +28 |

Table S2A. Clusters of the group Face contrast in each pipeline (one-sample t-test, n = 33; voxel-level pFWE < .05, no extent minimum), ordered by peak T within pipeline. Region is the AAL3 label holding the most voxels of the cluster; "not labeled" marks clusters with no voxel inside an AAL3 region. Extent is in 2 mm voxels. Coordinates are MNI (mm).

| Pipeline | Region (AAL3) | Extent (voxels) | Peak T | Peak x, y, z | Peak pFWE |
| --- | --- | --- | --- | --- | --- |
| SimpleSum | Fusiform_R | 12038 | 16.02 | -36, -62, -16 | < .001 |
| SimpleSum | Insula_R | 652 | 11.51 | 36, 20, -2 | < .001 |
| SimpleSum | Supp_Motor_Area_L | 779 | 11.32 | -6, 18, 46 | < .001 |
| SimpleSum | Insula_L | 508 | 11.22 | -32, 26, 2 | < .001 |
| SimpleSum | Frontal_Inf_Oper_R | 1496 | 10.24 | 46, 16, 28 | < .001 |
| SimpleSum | Frontal_Inf_Tri_L | 1130 | 10.17 | -42, 4, 28 | < .001 |
| SimpleSum | Cingulate_Mid_R | 413 | 9.08 | 6, -20, 28 | < .001 |
| SimpleSum | Angular_R | 285 | 8.83 | 32, -54, 46 | < .001 |
| SimpleSum | Hippocampus_R | 175 | 8.36 | 22, -30, -2 | < .001 |
| SimpleSum | Parietal_Inf_L | 374 | 8.34 | -28, -60, 44 | < .001 |
| SimpleSum | Temporal_Pole_Sup_L | 128 | 7.98 | -26, 10, -32 | < .001 |
| SimpleSum | Precuneus_R | 145 | 7.65 | 14, -62, 40 | < .001 |
| SimpleSum | Amygdala_R | 96 | 7.53 | 20, -6, -14 | < .001 |
| SimpleSum | Thal_LGN_L | 46 | 7.07 | -22, -26, -6 | .002 |
| SimpleSum | Temporal_Mid_L | 42 | 6.57 | -52, -56, 6 | .006 |
| SimpleSum | Occipital_Mid_R | 32 | 6.38 | 30, -74, 24 | .009 |
| SimpleSum | Temporal_Mid_R | 42 | 6.34 | 52, -18, -8 | .010 |
| SimpleSum | Fusiform_R | 33 | 6.25 | 38, -10, -30 | .013 |
| SimpleSum | Fusiform_L | 11 | 6.22 | -32, -10, -32 | .014 |
| SimpleSum | Amygdala_L | 20 | 6.22 | -20, -6, -16 | .014 |
| SimpleSum | Precuneus_L | 22 | 6.19 | -10, -68, 36 | .015 |
| SimpleSum | not labeled | 16 | 6.16 | -6, -2, -12 | .016 |
| SimpleSum | Occipital_Mid_L | 12 | 6.02 | -28, -76, 24 | .022 |
| SimpleSum | Temporal_Pole_Sup_R | 8 | 5.92 | 30, 10, -26 | .028 |
| SimpleSum | not labeled | 2 | 5.86 | -8, -30, -6 | .033 |
| SimpleSum | Cerebellum_Crus2_L | 5 | 5.80 | -10, -76, -38 | .037 |
| SimpleSum | Temporal_Pole_Mid_R | 4 | 5.79 | 56, 6, -18 | .038 |
| SimpleSum | ParaHippocampal_R | 1 | 5.70 | 24, 12, -32 | .047 |
| SimpleSum | not labeled | 1 | 5.69 | 10, -28, -6 | .049 |
| SimpleSum | Amygdala_L | 1 | 5.68 | -30, -2, -20 | .050 |
| SimpleSum | not labeled | 1 | 5.68 | 10, -24, -10 | .050 |
| Optcom | Fusiform_R | 12375 | 16.95 | -38, -62, -16 | < .001 |
| Optcom | Frontal_Inf_Tri_L | 1604 | 12.07 | -30, 22, 2 | < .001 |
| Optcom | Insula_R | 701 | 11.97 | 36, 20, -2 | < .001 |
| Optcom | Frontal_Inf_Oper_R | 1328 | 10.68 | 46, 14, 26 | < .001 |
| Optcom | Supp_Motor_Area_L | 665 | 10.00 | 2, 16, 48 | < .001 |
| Optcom | Cingulate_Mid_R | 421 | 9.49 | -4, -20, 26 | < .001 |
| Optcom | Angular_R | 306 | 8.91 | 30, -56, 44 | < .001 |
| Optcom | Parietal_Inf_L | 415 | 8.66 | -32, -52, 42 | < .001 |
| Optcom | Precuneus_R | 129 | 7.85 | 14, -64, 38 | < .001 |
| Optcom | Temporal_Pole_Sup_L | 114 | 7.57 | -26, 8, -32 | < .001 |
| Optcom | Hippocampus_L | 125 | 7.43 | -6, -2, -14 | < .001 |
| Optcom | Hippocampus_R | 132 | 7.28 | 20, -6, -16 | < .001 |
| Optcom | Fusiform_R | 106 | 7.12 | 36, -10, -34 | .001 |
| Optcom | Hippocampus_L | 47 | 6.88 | -22, -26, -6 | .002 |
| Optcom | Temporal_Mid_L | 70 | 6.49 | -52, -58, 6 | .006 |
| Optcom | Temporal_Pole_Mid_R | 22 | 6.41 | 54, 0, -16 | .008 |
| Optcom | Temporal_Mid_R | 24 | 6.14 | 52, -24, -8 | .014 |
| Optcom | Cerebellum_Crus1_L | 12 | 6.08 | -8, -76, -28 | .017 |
| Optcom | Precuneus_L | 31 | 6.06 | -10, -68, 36 | .017 |
| Optcom | Lingual_L | 42 | 6.05 | -6, -30, -8 | .018 |
| Optcom | Frontal_Mid_2_L | 7 | 5.86 | -28, -2, 50 | .028 |
| Optcom | Hippocampus_L | 7 | 5.79 | -32, -4, -18 | .033 |
| Optcom | not labeled | 1 | 5.65 | 6, 0, 28 | .047 |
| ME-ICA | Fusiform_R | 15249 | 16.34 | -38, -60, -16 | < .001 |
| ME-ICA | Frontal_Inf_Tri_R | 2670 | 13.93 | 34, 20, -2 | < .001 |
| ME-ICA | Insula_L | 766 | 13.12 | -32, 22, 0 | < .001 |
| ME-ICA | Supp_Motor_Area_L | 827 | 10.90 | 4, 14, 50 | < .001 |
| ME-ICA | Frontal_Inf_Tri_L | 1169 | 10.33 | -42, 4, 28 | < .001 |
| ME-ICA | Cingulate_Mid_R | 516 | 9.88 | -4, -22, 26 | < .001 |
| ME-ICA | Angular_R | 374 | 9.70 | 32, -58, 44 | < .001 |
| ME-ICA | Parietal_Inf_L | 512 | 8.79 | -26, -60, 42 | < .001 |
| ME-ICA | Fusiform_R | 580 | 8.44 | 20, -6, -16 | < .001 |
| ME-ICA | Precuneus_R | 143 | 7.77 | 14, -64, 38 | < .001 |
| ME-ICA | Precuneus_L | 49 | 6.39 | -8, -70, 36 | .008 |
| ME-ICA | Frontal_Mid_2_L | 22 | 6.19 | -28, -2, 50 | .013 |
| ME-ICA | SN_pc_L | 5 | 5.98 | -10, -22, -10 | .021 |
| ME-ICA | Temporal_Mid_R | 14 | 5.97 | 52, -24, -8 | .022 |
| ME-ICA | Cerebellum_Crus1_R | 11 | 5.91 | 10, -78, -26 | .025 |
| ME-ICA | ACC_sup_R | 6 | 5.85 | 6, 0, 28 | .029 |
| ME-ICA | Temporal_Pole_Sup_L | 1 | 5.82 | -38, 24, -28 | .032 |
| ME-ICA | not labeled | 2 | 5.71 | 0, 2, 26 | .040 |

Table S2B. Clusters of the group Motor contrast in each pipeline (one-sample t-test, n = 33; voxel-level pFWE < .05, no extent minimum), ordered by peak T within pipeline. Region is the AAL3 label holding the most voxels of the cluster; "not labeled" marks clusters with no voxel inside an AAL3 region. Extent is in 2 mm voxels. Coordinates are MNI (mm).

| Pipeline | Region (AAL3) | Extent (voxels) | Peak T | Peak x, y, z | Peak pFWE |
| --- | --- | --- | --- | --- | --- |
| SimpleSum | Temporal_Mid_L | 3570 | 10.94 | -60, -46, 4 | < .001 |
| SimpleSum | Frontal_Mid_2_L | 2373 | 10.82 | -46, 4, 40 | < .001 |
| SimpleSum | Supp_Motor_Area_L | 1721 | 10.04 | 8, 2, 52 | < .001 |
| SimpleSum | Precentral_R | 674 | 8.60 | 42, -18, 48 | < .001 |
| SimpleSum | Calcarine_R | 1797 | 8.33 | 38, -38, 0 | < .001 |
| SimpleSum | Occipital_Inf_R | 80 | 7.78 | 32, -96, -12 | < .001 |
| SimpleSum | Cerebellum_6_R | 800 | 7.77 | 36, -56, -32 | < .001 |
| SimpleSum | Cingulate_Post_L | 242 | 7.63 | -6, -30, 28 | < .001 |
| SimpleSum | Thal_VPL_R | 136 | 7.46 | 12, -18, 6 | < .001 |
| SimpleSum | Parietal_Inf_L | 910 | 7.46 | -32, -46, 42 | < .001 |
| SimpleSum | Frontal_Mid_2_R | 260 | 7.39 | 26, 40, 20 | < .001 |
| SimpleSum | Thal_MDm_L | 108 | 7.12 | -8, -16, 6 | .001 |
| SimpleSum | Angular_R | 52 | 6.48 | 34, -58, 42 | .006 |
| SimpleSum | Cingulate_Post_L | 21 | 6.36 | -12, -42, 8 | .009 |
| SimpleSum | Frontal_Sup_2_R | 15 | 6.12 | 30, 2, 50 | .015 |
| SimpleSum | Cingulate_Post_R | 6 | 6.12 | 14, -50, 26 | .016 |
| SimpleSum | Parietal_Inf_L | 26 | 6.08 | -46, -34, 42 | .017 |
| SimpleSum | Cerebellum_Crus2_R | 4 | 6.02 | 10, -78, -38 | .020 |
| SimpleSum | Postcentral_L | 34 | 6.01 | -56, -22, 22 | .020 |
| SimpleSum | Cingulate_Post_R | 5 | 6.00 | 10, -38, 14 | .020 |
| SimpleSum | not labeled | 7 | 5.94 | 30, -24, 24 | .024 |
| SimpleSum | Rolandic_Oper_R | 12 | 5.86 | 50, -18, 18 | .029 |
| SimpleSum | Postcentral_L | 5 | 5.81 | -54, -18, 46 | .032 |
| SimpleSum | Red_N_L | 1 | 5.80 | -8, -20, -10 | .034 |
| SimpleSum | Precuneus_L | 25 | 5.79 | -4, -64, 46 | .034 |
| SimpleSum | Frontal_Inf_Tri_R | 3 | 5.73 | 30, 24, 26 | .039 |
| SimpleSum | Precuneus_L | 1 | 5.66 | -6, -70, 40 | .047 |
| SimpleSum | Precuneus_R | 1 | 5.63 | 6, -56, 38 | .050 |
| Optcom | Temporal_Mid_L | 4467 | 10.82 | -60, -46, 4 | < .001 |
| Optcom | Supp_Motor_Area_L | 1930 | 10.56 | 10, -2, 52 | < .001 |
| Optcom | Frontal_Mid_2_L | 2238 | 10.39 | -44, 2, 38 | < .001 |
| Optcom | Precentral_R | 423 | 8.86 | 44, -18, 48 | < .001 |
| Optcom | Temporal_Mid_R | 1593 | 8.67 | 40, -40, 0 | < .001 |
| Optcom | Parietal_Inf_L | 808 | 7.78 | -32, -48, 40 | < .001 |
| Optcom | Thal_VPL_R | 164 | 7.69 | 10, -18, 4 | < .001 |
| Optcom | Cingulate_Post_L | 359 | 7.66 | -6, -30, 26 | < .001 |
| Optcom | Frontal_Mid_2_R | 223 | 7.62 | 30, 38, 30 | < .001 |
| Optcom | Thal_MDm_L | 128 | 7.26 | -8, -18, 6 | < .001 |
| Optcom | Precuneus_R | 23 | 6.66 | 14, -50, 24 | .004 |
| Optcom | Angular_R | 60 | 6.29 | 32, -60, 42 | .009 |
| Optcom | Occipital_Inf_R | 20 | 6.20 | 30, -96, -12 | .012 |
| Optcom | Precuneus_L | 16 | 6.02 | -8, -54, 36 | .018 |
| Optcom | Red_N_L | 7 | 6.02 | -8, -22, -10 | .018 |
| Optcom | Parietal_Inf_L | 21 | 6.02 | -44, -34, 40 | .018 |
| Optcom | Precentral_R | 9 | 5.96 | 30, 0, 50 | .020 |
| Optcom | Frontal_Inf_Tri_R | 6 | 5.96 | 34, 26, 26 | .021 |
| Optcom | Postcentral_L | 18 | 5.91 | -50, -20, 18 | .023 |
| Optcom | Rolandic_Oper_R | 13 | 5.86 | 50, -20, 18 | .026 |
| Optcom | Calcarine_L | 23 | 5.82 | -12, -70, 4 | .028 |
| Optcom | Postcentral_L | 2 | 5.82 | -54, -20, 46 | .029 |
| Optcom | not labeled | 2 | 5.70 | -30, 4, 22 | .038 |
| Optcom | Precuneus_R | 4 | 5.69 | 6, -58, 38 | .039 |
| Optcom | not labeled | 1 | 5.65 | -8, -38, -26 | .042 |
| Optcom | not labeled | 2 | 5.62 | -30, 10, 18 | .046 |
| Optcom | Calcarine_L | 5 | 5.61 | -8, -70, 16 | .047 |
| ME-ICA | Temporal_Mid_L | 5819 | 11.58 | -60, -46, 4 | < .001 |
| ME-ICA | Frontal_Mid_2_L | 5290 | 10.84 | -46, 4, 40 | < .001 |
| ME-ICA | Precentral_R | 559 | 8.99 | 42, -18, 46 | < .001 |
| ME-ICA | Temporal_Mid_R | 2548 | 8.45 | 34, -40, -2 | < .001 |
| ME-ICA | Thal_VPL_R | 246 | 8.16 | 10, -18, 2 | < .001 |
| ME-ICA | Red_N_L | 167 | 7.59 | -8, -22, -10 | < .001 |
| ME-ICA | Frontal_Mid_2_R | 285 | 7.47 | 28, 38, 20 | < .001 |
| ME-ICA | Thal_MDm_L | 159 | 7.07 | -8, -18, 4 | .001 |
| ME-ICA | Angular_R | 92 | 6.56 | 32, -58, 42 | .005 |
| ME-ICA | Frontal_Inf_Tri_R | 26 | 6.55 | 32, 24, 24 | .005 |
| ME-ICA | Frontal_Mid_2_R | 32 | 6.47 | 30, 0, 50 | .006 |
| ME-ICA | Hippocampus_L | 23 | 6.39 | -22, -26, -8 | .007 |
| ME-ICA | Precuneus_R | 12 | 6.36 | 14, -52, 26 | .008 |
| ME-ICA | Occipital_Inf_R | 23 | 6.27 | 30, -96, -12 | .010 |
| ME-ICA | not labeled | 15 | 6.10 | 32, -6, 30 | .014 |
| ME-ICA | not labeled | 17 | 6.08 | 0, -26, -40 | .015 |
| ME-ICA | Parietal_Inf_L | 29 | 6.06 | -44, -34, 40 | .016 |
| ME-ICA | Postcentral_L | 33 | 5.94 | -50, -20, 26 | .021 |
| ME-ICA | Postcentral_L | 3 | 5.86 | -54, -20, 46 | .025 |
| ME-ICA | Precuneus_L | 14 | 5.77 | -6, -62, 46 | .032 |
| ME-ICA | not labeled | 3 | 5.77 | -44, -24, -12 | .032 |
| ME-ICA | Lingual_L | 3 | 5.75 | -16, -56, 0 | .033 |
| ME-ICA | Precuneus_L | 2 | 5.71 | -6, -52, 38 | .036 |
| ME-ICA | Temporal_Sup_L | 3 | 5.69 | -46, -46, 16 | .038 |
| ME-ICA | not labeled | 1 | 5.65 | 16, -4, 36 | .041 |
| ME-ICA | not labeled | 1 | 5.63 | -32, -10, 38 | .044 |
| ME-ICA | Red_N_R | 1 | 5.63 | 4, -18, -14 | .044 |

Table S3A. Number of suprathreshold voxels of the group Face contrast (voxel-level pFWE < .05) in each AAL3 region, for each pipeline, ordered by the largest count. A dash marks regions with no suprathreshold voxel in that pipeline. AAL3 does not cover the whole brain, so the counts sum to less than the map extent. Labeled voxels: SimpleSum 17,113 of 18,518 (92%); Optcom 17,204 of 18,684 (92%); ME-ICA 20,603 of 22,916 (90%).

| Region (AAL3) | SimpleSum | Optcom | ME-ICA |
| --- | --- | --- | --- |
| Fusiform_R | 1557 | 1568 | 1674 |
| Fusiform_L | 1285 | 1331 | 1427 |
| Occipital_Mid_L | 1059 | 1068 | 1374 |
| Lingual_R | 868 | 821 | 947 |
| Occipital_Mid_R | 564 | 618 | 845 |
| Occipital_Inf_L | 740 | 768 | 804 |
| Occipital_Inf_R | 684 | 777 | 785 |
| Lingual_L | 681 | 653 | 742 |
| Temporal_Mid_R | 622 | 659 | 714 |
| Frontal_Inf_Tri_R | 417 | 396 | 610 |
| Cerebellum_6_R | 503 | 550 | 589 |
| Frontal_Inf_Tri_L | 520 | 451 | 560 |
| Frontal_Inf_Oper_R | 419 | 427 | 551 |
| Cerebellum_Crus1_L | 224 | 386 | 532 |
| Cerebellum_6_L | 427 | 498 | 510 |
| Temporal_Inf_R | 412 | 448 | 506 |
| Insula_L | 331 | 406 | 462 |
| Calcarine_L | 448 | 394 | 401 |
| Insula_R | 307 | 349 | 415 |
| Precentral_R | 365 | 349 | 375 |
| Precentral_L | 347 | 318 | 361 |
| Temporal_Inf_L | 357 | 351 | 355 |
| Calcarine_R | 352 | 272 | 279 |
| Supp_Motor_Area_L | 336 | 273 | 293 |
| Frontal_Inf_Oper_L | 276 | 289 | 331 |
| Occipital_Sup_R | 200 | 168 | 263 |
| Parietal_Inf_L | 221 | 227 | 263 |
| Frontal_Mid_2_R | 238 | 90 | 130 |
| Cerebellum_Crus1_R | 45 | 131 | 221 |
| Supp_Motor_Area_R | 168 | 158 | 216 |
| Temporal_Sup_R | 190 | 108 | 131 |
| Temporal_Mid_L | 58 | 75 | 183 |
| Angular_R | 143 | 161 | 181 |
| Cuneus_R | 167 | 162 | 175 |
| ParaHippocampal_R | 23 | 65 | 169 |
| Hippocampus_R | 89 | 113 | 164 |
| Occipital_Sup_L | 161 | 107 | 155 |
| Cingulate_Mid_R | 123 | 104 | 140 |
| ParaHippocampal_L | 9 | 18 | 137 |
| Frontal_Inf_Orb_2_R | 95 | 104 | 136 |
| Precuneus_R | 125 | 103 | 122 |
| Hippocampus_L | 20 | 52 | 114 |
| Temporal_Pole_Sup_L | 114 | 93 | 82 |
| Frontal_Sup_Medial_L | 105 | 81 | 96 |
| Amygdala_R | 41 | 47 | 104 |
| Cerebellum_4_5_R | 60 | 90 | 97 |
| Frontal_Mid_2_L | 89 | 21 | 36 |
| Amygdala_L | 19 | 16 | 88 |
| Parietal_Sup_L | 66 | 63 | 84 |
| Parietal_Inf_R | 69 | 56 | 71 |
| Frontal_Sup_Medial_R | 68 | 44 | 60 |
| Frontal_Inf_Orb_2_L | 31 | 41 | 56 |
| Cingulate_Mid_L | 33 | 33 | 51 |
| Precuneus_L | 22 | 31 | 50 |
| OFCpost_R | 18 | 32 | 46 |
| Angular_L | 15 | 32 | 38 |
| Parietal_Sup_R | 34 | 28 | 35 |
| Thal_LGN_R | 28 | 16 | 17 |
| Cerebellum_4_5_L | 16 | 24 | 20 |
| Cerebellum_Crus2_L | 5 | 3 | 23 |
| OFCant_R | 9 | 15 | 22 |
| OFCpost_L | 1 | — | 22 |
| OFCmed_R | 2 | 6 | 20 |
| Temporal_Pole_Mid_L | 2 | 4 | 20 |
| Thal_LGN_L | 20 | 7 | 8 |
| Frontal_Sup_2_L | 18 | 7 | 9 |
| Putamen_R | 7 | 9 | 18 |
| Olfactory_L | — | — | 15 |
| Cingulate_Post_L | 5 | 10 | 14 |
| Thal_PuI_R | 12 | 7 | 9 |
| Temporal_Pole_Mid_R | 4 | 11 | — |
| Cingulate_Post_R | 2 | 5 | 8 |
| Temporal_Pole_Sup_R | 8 | — | 2 |
| Thal_PuI_L | 4 | 2 | 7 |
| Thal_PuM_L | 1 | 1 | 7 |
| Thal_PuM_R | 7 | 2 | 6 |
| N_Acc_L | — | — | 4 |
| Olfactory_R | — | — | 4 |
| SN_pr_R | — | — | 3 |
| Vermis_6 | — | — | 2 |
| ACC_sup_R | — | — | 1 |
| Pallidum_L | — | — | 1 |
| Rolandic_Oper_R | — | — | 1 |
| SN_pc_L | — | — | 1 |
| SN_pc_R | — | — | 1 |
| Thal_MGN_L | 1 | 1 | 1 |
| Thal_MGN_R | 1 | — | — |
| VTA_R | — | — | 1 |

Table S3B. Number of suprathreshold voxels of the group Motor contrast (voxel-level pFWE < .05) in each AAL3 region, for each pipeline, ordered by the largest count. A dash marks regions with no suprathreshold voxel in that pipeline. AAL3 does not cover the whole brain, so the counts sum to less than the map extent. Labeled voxels: SimpleSum 10,870 of 12,889 (84%); Optcom 10,166 of 12,565 (81%); ME-ICA 12,280 of 15,406 (80%).

| Region (AAL3) | SimpleSum | Optcom | ME-ICA |
| --- | --- | --- | --- |
| Temporal_Mid_L | 991 | 978 | 1028 |
| Cerebellum_6_L | 537 | 612 | 661 |
| Frontal_Mid_2_L | 651 | 564 | 644 |
| Supp_Motor_Area_L | 528 | 525 | 632 |
| Precentral_L | 597 | 467 | 613 |
| Supp_Motor_Area_R | 499 | 500 | 521 |
| Fusiform_L | 469 | 442 | 433 |
| Precentral_R | 462 | 274 | 350 |
| Calcarine_R | 446 | 194 | 306 |
| Occipital_Inf_L | 406 | 310 | 309 |
| Insula_L | 188 | 296 | 394 |
| Cerebellum_Crus1_L | 197 | 297 | 362 |
| Temporal_Mid_R | 318 | 344 | 350 |
| Frontal_Inf_Tri_L | 249 | 295 | 344 |
| Cingulate_Mid_R | 233 | 246 | 322 |
| Cerebellum_6_R | 271 | 280 | 319 |
| Parietal_Inf_L | 268 | 292 | 311 |
| Frontal_Sup_2_L | 281 | 246 | 254 |
| Cerebellum_Crus1_R | 158 | 201 | 272 |
| Cingulate_Mid_L | 138 | 175 | 239 |
| Temporal_Inf_L | 239 | 174 | 147 |
| Frontal_Inf_Oper_L | 173 | 183 | 229 |
| Temporal_Sup_L | 194 | 173 | 146 |
| Temporal_Sup_R | 194 | 119 | 126 |
| Occipital_Mid_L | 184 | 166 | 168 |
| Frontal_Mid_2_R | 152 | 128 | 176 |
| Calcarine_L | 167 | 47 | 144 |
| Cerebellum_4_5_L | 49 | 72 | 167 |
| Postcentral_R | 138 | 110 | 138 |
| Vermis_4_5 | 54 | 45 | 130 |
| Cingulate_Post_L | 85 | 105 | 129 |
| Cuneus_R | 115 | 56 | 69 |
| Cingulate_Post_R | 28 | 91 | 114 |
| Parietal_Sup_L | 89 | 102 | 114 |
| Vermis_7 | 68 | 64 | 103 |
| Vermis_6 | 73 | 54 | 96 |
| Frontal_Sup_2_R | 94 | 66 | 83 |
| Angular_R | 52 | 56 | 85 |
| Occipital_Inf_R | 80 | 20 | 23 |
| Thal_VPL_R | 45 | 56 | 75 |
| Precuneus_L | 39 | 58 | 74 |
| Temporal_Pole_Sup_L | 35 | 34 | 74 |
| SupraMarginal_L | 73 | 64 | 61 |
| Occipital_Sup_L | 39 | 51 | 68 |
| Lingual_L | 67 | 43 | 56 |
| Hippocampus_R | 38 | 37 | 63 |
| Thal_VL_R | 41 | 37 | 58 |
| Cuneus_L | 12 | 19 | 56 |
| Fusiform_R | 52 | 24 | 18 |
| Precuneus_R | 21 | 35 | 51 |
| Thal_MDm_L | 32 | 45 | 50 |
| Frontal_Sup_Medial_L | 27 | 24 | 39 |
| Hippocampus_L | 3 | 2 | 38 |
| Lingual_R | 35 | 21 | 19 |
| Postcentral_L | 35 | 14 | 28 |
| Thal_IL_R | 13 | 20 | 33 |
| Cerebellum_Crus2_R | 6 | 11 | 32 |
| Red_N_L | 1 | 2 | 30 |
| Angular_L | 6 | 29 | 29 |
| Thal_MDl_L | 27 | 27 | 29 |
| Thal_MDm_R | 10 | 21 | 29 |
| Thal_PuM_L | 8 | 16 | 24 |
| Thal_PuA_R | 11 | 16 | 21 |
| Thal_VL_L | 21 | 14 | 17 |
| Thal_IL_L | 6 | 9 | 19 |
| Thal_MDl_R | 16 | 12 | 12 |
| Frontal_Inf_Tri_R | 2 | 6 | 15 |
| Thal_PuA_L | 10 | 10 | 15 |
| ACC_sup_R | — | 6 | 13 |
| Rolandic_Oper_R | 12 | 13 | — |
| Cerebellum_Crus2_L | 2 | 1 | 12 |
| Frontal_Inf_Orb_2_L | 4 | 4 | 11 |
| Rolandic_Oper_L | — | 2 | 11 |
| SN_pc_L | — | — | 9 |
| Thal_PuM_R | — | 2 | 9 |
| Vermis_8 | — | — | 7 |
| ACC_sup_L | — | — | 5 |
| Thal_VPL_L | 4 | 4 | 5 |
| Cerebellum_4_5_R | 2 | 3 | 3 |
| Cerebellum_8_L | — | — | 3 |
| Occipital_Mid_R | — | 3 | 3 |
| ParaHippocampal_R | — | 2 | 3 |
| Parietal_Inf_R | — | — | 1 |
| Red_N_R | — | — | 1 |

Table S4A. Small-volume correction for the group Face contrast within each 8 mm sphere (257 voxels), for each pipeline: peak T, peak MNI coordinate and small-volume-corrected pFWE. "none" marks spheres with no suprathreshold voxel.

| Sphere | Center x, y, z | SimpleSum peak T | SimpleSum peak x, y, z | SimpleSum pFWE | Optcom peak T | Optcom peak x, y, z | Optcom pFWE | ME-ICA peak T | ME-ICA peak x, y, z | ME-ICA pFWE |
| --- | --- | --- | --- | --- | --- | --- | --- | --- | --- | --- |
| L FFA | -42, -52, -20 | 13.46 | -38, -50, -20 | < .001 | 16.02 | -38, -58, -18 | < .001 | 15.75 | -38, -58, -18 | < .001 |
| R FFA | 40, -52, -22 | 15.70 | 36, -50, -18 | < .001 | 16.09 | 36, -46, -20 | < .001 | 15.24 | 36, -52, -16 | < .001 |
| L OFA | -48, -82, -6 | 9.02 | -42, -78, -8 | < .001 | 9.86 | -44, -78, -10 | < .001 | 10.33 | -44, -78, -10 | < .001 |
| R OFA | 48, -82, -6 | 10.29 | 42, -78, -6 | < .001 | 10.82 | 42, -78, -8 | < .001 | 11.34 | 42, -78, -8 | < .001 |
| L pSTS | -52, -52, 6 | 6.57 | -52, -56, 6 | < .001 | 6.49 | -52, -58, 6 | < .001 | 7.20 | -52, -58, 4 | < .001 |
| R pSTS | 52, -52, 6 | 6.97 | 52, -44, 6 | < .001 | 7.35 | 54, -46, 10 | < .001 | 7.39 | 50, -52, 6 | < .001 |
| L Amygdala | -20, -8, -14 | 6.22 | -20, -6, -16 | < .001 | 6.36 | -20, -8, -16 | < .001 | 6.92 | -20, -8, -16 | < .001 |
| R Amygdala | 20, -6, -16 | 7.53 | 20, -6, -14 | < .001 | 7.28 | 20, -6, -16 | < .001 | 8.44 | 20, -6, -16 | < .001 |

Table S4B. Small-volume correction for the group Motor contrast within each 8 mm sphere (257 voxels), for each pipeline: peak T, peak MNI coordinate and small-volume-corrected pFWE. "none" marks spheres with no suprathreshold voxel.

| Sphere | Center x, y, z | SimpleSum peak T | SimpleSum peak x, y, z | SimpleSum pFWE | Optcom peak T | Optcom peak x, y, z | Optcom pFWE | ME-ICA peak T | ME-ICA peak x, y, z | ME-ICA pFWE |
| --- | --- | --- | --- | --- | --- | --- | --- | --- | --- | --- |
| L M1 | -38, -22, 56 | none |  |  | none |  |  | none |  |  |
| R M1 | 40, -18, 60 | 7.29 | 44, -18, 54 | < .001 | 7.08 | 44, -18, 54 | < .001 | 7.29 | 44, -18, 54 | < .001 |
| SMA | -2, 0, 54 | 9.35 | -2, 8, 54 | < .001 | 10.29 | -2, 6, 52 | < .001 | 10.15 | -2, 6, 52 | < .001 |
| L Putamen | -26, -6, 0 | none |  |  | none |  |  | 3.77 | -20, -6, 4 | .010 |
| R Putamen | 24, -4, 8 | none |  |  | none |  |  | 3.90 | 20, -6, 2 | .007 |
| L Thalamus | -14, -20, 6 | 7.12 | -8, -16, 6 | < .001 | 7.26 | -8, -18, 6 | < .001 | 7.07 | -8, -18, 4 | < .001 |
| R Thalamus | 14, -18, 6 | 7.46 | 12, -18, 6 | < .001 | 7.69 | 10, -18, 4 | < .001 | 8.16 | 10, -18, 2 | < .001 |
| L Cerebellum | -24, -54, -24 | 7.86 | -30, -56, -28 | < .001 | 7.70 | -30, -56, -28 | < .001 | 8.07 | -30, -56, -28 | < .001 |
| R Cerebellum | 20, -54, -24 | 5.27 | 26, -58, -26 | < .001 | 4.92 | 26, -58, -26 | < .001 | 4.93 | 24, -60, -26 | < .001 |

Table S5. ICA decomposition for each of the 138 runs: number of volumes, components retained by PCA, components accepted and rejected by the decision tree, percentage of variance in the decomposition accounted for by the rejected components, and percentage of degrees of freedom remaining with 28 model columns before and after removal of the rejected components. Session 1 is the cube task and session 2 the face task.

| Participant | Session | Run | Volumes | PCA components | Accepted | Rejected | Variance rejected (%) | Degrees of freedom before (%) | Degrees of freedom after (%) |
| --- | --- | --- | --- | --- | --- | --- | --- | --- | --- |
| 1 | 1 | 1 | 577 | 134 | 67 | 67 | 64.6 | 95.1 | 83.5 |
| 1 | 1 | 2 | 580 | 178 | 73 | 105 | 70.9 | 95.2 | 77.1 |
| 1 | 2 | 1 | 454 | 87 | 44 | 43 | 84.0 | 93.8 | 84.4 |
| 1 | 2 | 2 | 529 | 142 | 58 | 84 | 76.5 | 94.7 | 78.8 |
| 2 | 1 | 1 | 566 | 42 | 21 | 21 | 93.2 | 95.1 | 91.3 |
| 2 | 1 | 2 | 508 | 37 | 18 | 19 | 92.3 | 94.5 | 90.7 |
| 2 | 2 | 1 | 441 | 31 | 16 | 15 | 91.5 | 93.7 | 90.2 |
| 2 | 2 | 2 | 420 | 31 | 16 | 15 | 87.3 | 93.3 | 89.8 |
| 3 | 1 | 1 | 544 | 42 | 24 | 18 | 83.8 | 94.9 | 91.5 |
| 3 | 1 | 2 | 516 | 41 | 25 | 16 | 81.3 | 94.6 | 91.5 |
| 3 | 2 | 1 | 426 | 40 | 23 | 17 | 74.5 | 93.4 | 89.4 |
| 3 | 2 | 2 | 421 | 57 | 34 | 23 | 88.5 | 93.3 | 87.9 |
| 4 | 1 | 1 | 608 | 71 | 38 | 33 | 80.6 | 95.4 | 90.0 |
| 4 | 1 | 2 | 522 | 107 | 53 | 54 | 82.6 | 94.6 | 84.3 |
| 4 | 2 | 1 | 448 | 59 | 31 | 28 | 81.5 | 93.8 | 87.5 |
| 4 | 2 | 2 | 427 | 64 | 35 | 29 | 82.6 | 93.4 | 86.7 |
| 5 | 1 | 1 | 540 | 38 | 18 | 20 | 91.9 | 94.8 | 91.1 |
| 5 | 1 | 2 | 536 | 37 | 19 | 18 | 90.3 | 94.8 | 91.4 |
| 5 | 2 | 1 | 480 | 38 | 18 | 20 | 92.2 | 94.2 | 90.0 |
| 5 | 2 | 2 | 433 | 31 | 19 | 12 | 79.5 | 93.5 | 90.8 |
| 6 | 1 | 1 | 526 | 37 | 25 | 12 | 91.1 | 94.7 | 92.4 |
| 6 | 1 | 2 | 494 | 32 | 21 | 11 | 91.9 | 94.3 | 92.1 |
| 6 | 2 | 1 | 440 | 29 | 14 | 15 | 90.0 | 93.6 | 90.2 |
| 6 | 2 | 2 | 407 | 27 | 13 | 14 | 91.1 | 93.1 | 89.7 |
| 7 | 1 | 1 | 571 | 66 | 38 | 28 | 76.7 | 95.1 | 90.2 |
| 7 | 1 | 2 | 528 | 76 | 42 | 34 | 80.3 | 94.7 | 88.3 |
| 7 | 2 | 1 | 533 | 58 | 37 | 21 | 71.9 | 94.7 | 90.8 |
| 7 | 2 | 2 | 450 | 59 | 37 | 22 | 69.7 | 93.8 | 88.9 |
| 8 | 1 | 1 | 540 | 43 | 26 | 17 | 78.9 | 94.8 | 91.7 |
| 8 | 1 | 2 | 514 | 53 | 34 | 19 | 80.1 | 94.6 | 90.9 |
| 8 | 2 | 1 | 403 | 46 | 25 | 21 | 87.4 | 93.1 | 87.8 |
| 8 | 2 | 2 | 414 | 55 | 34 | 21 | 83.0 | 93.2 | 88.2 |
| 9 | 1 | 1 | 545 | 48 | 23 | 25 | 90.2 | 94.9 | 90.3 |
| 9 | 1 | 2 | 521 | 65 | 29 | 36 | 89.1 | 94.6 | 87.7 |
| 9 | 2 | 1 | 467 | 59 | 29 | 30 | 91.6 | 94.0 | 87.6 |
| 9 | 2 | 2 | 433 | 62 | 34 | 28 | 88.0 | 93.5 | 87.1 |
| 10 | 1 | 1 | 530 | 38 | 19 | 19 | 86.8 | 94.7 | 91.1 |
| 10 | 1 | 2 | 533 | 44 | 26 | 18 | 77.2 | 94.7 | 91.4 |
| 10 | 2 | 1 | 410 | 39 | 23 | 16 | 85.5 | 93.2 | 89.3 |
| 10 | 2 | 2 | 413 | 46 | 26 | 20 | 81.6 | 93.2 | 88.4 |
| 11 | 1 | 1 | 594 | 73 | 43 | 30 | 91.2 | 95.3 | 90.2 |
| 11 | 1 | 2 | 613 | 72 | 38 | 34 | 83.7 | 95.4 | 89.9 |
| 11 | 2 | 1 | 542 | 92 | 39 | 53 | 88.2 | 94.8 | 85.1 |
| 11 | 2 | 2 | 457 | 107 | 49 | 58 | 80.6 | 93.9 | 81.2 |
| 12 | 1 | 1 | 559 | 41 | 22 | 19 | 88.3 | 95.0 | 91.6 |
| 12 | 1 | 2 | 519 | 41 | 24 | 17 | 81.2 | 94.6 | 91.3 |
| 12 | 2 | 1 | 468 | 41 | 23 | 18 | 84.8 | 94.0 | 90.2 |
| 12 | 2 | 2 | 429 | 40 | 24 | 16 | 77.1 | 93.5 | 89.7 |
| 13 | 1 | 1 | 569 | 47 | 20 | 27 | 92.5 | 95.1 | 90.3 |
| 13 | 1 | 2 | 543 | 43 | 24 | 19 | 85.1 | 94.8 | 91.3 |
| 13 | 2 | 1 | 442 | 42 | 20 | 22 | 92.8 | 93.7 | 88.7 |
| 13 | 2 | 2 | 418 | 35 | 16 | 19 | 87.8 | 93.3 | 88.8 |
| 14 | 1 | 1 | 510 | 47 | 19 | 28 | 93.7 | 94.5 | 89.0 |
| 14 | 1 | 2 | 514 | 49 | 30 | 19 | 74.9 | 94.6 | 90.9 |
| 14 | 2 | 1 | 416 | 45 | 26 | 19 | 34.1 | 93.3 | 88.7 |
| 14 | 2 | 2 | 410 | 46 | 27 | 19 | 47.6 | 93.2 | 88.5 |
| 15 | 1 | 1 | 498 | 49 | 25 | 24 | 96.1 | 94.4 | 89.6 |
| 15 | 1 | 2 | 480 | 44 | 28 | 16 | 87.1 | 94.2 | 90.8 |
| 16 | 1 | 1 | 577 | 44 | 26 | 18 | 85.0 | 95.1 | 92.0 |
| 16 | 1 | 2 | 519 | 40 | 28 | 12 | 75.1 | 94.6 | 92.3 |
| 16 | 2 | 1 | 479 | 45 | 27 | 18 | 89.2 | 94.2 | 90.4 |
| 16 | 2 | 2 | 417 | 44 | 30 | 14 | 86.2 | 93.3 | 89.9 |
| 17 | 1 | 1 | 615 | 56 | 30 | 26 | 79.2 | 95.4 | 91.2 |
| 17 | 1 | 2 | 546 | 91 | 36 | 55 | 88.1 | 94.9 | 84.8 |
| 17 | 2 | 1 | 491 | 74 | 41 | 33 | 46.8 | 94.3 | 87.6 |
| 17 | 2 | 2 | 480 | 65 | 33 | 32 | 87.0 | 94.2 | 87.5 |
| 18 | 1 | 1 | 565 | 67 | 44 | 23 | 66.5 | 95.0 | 91.0 |
| 18 | 1 | 2 | 543 | 62 | 37 | 25 | 79.6 | 94.8 | 90.2 |
| 18 | 2 | 1 | 513 | 79 | 45 | 34 | 86.6 | 94.5 | 87.9 |
| 18 | 2 | 2 | 471 | 62 | 35 | 27 | 81.7 | 94.1 | 88.3 |
| 19 | 1 | 1 | 534 | 58 | 27 | 31 | 85.3 | 94.8 | 89.0 |
| 19 | 1 | 2 | 505 | 64 | 24 | 40 | 90.1 | 94.5 | 86.5 |
| 19 | 2 | 1 | 447 | 53 | 30 | 23 | 80.2 | 93.7 | 88.6 |
| 19 | 2 | 2 | 414 | 53 | 24 | 29 | 84.9 | 93.2 | 86.2 |
| 20 | 2 | 1 | 468 | 65 | 42 | 23 | 89.5 | 94.0 | 89.1 |
| 20 | 2 | 2 | 426 | 84 | 54 | 30 | 69.9 | 93.4 | 86.4 |
| 22 | 1 | 1 | 535 | 49 | 31 | 18 | 86.6 | 94.8 | 91.4 |
| 22 | 1 | 2 | 546 | 81 | 36 | 45 | 88.4 | 94.9 | 86.6 |
| 22 | 2 | 1 | 484 | 51 | 30 | 21 | 81.7 | 94.2 | 89.9 |
| 22 | 2 | 2 | 437 | 90 | 44 | 46 | 88.7 | 93.6 | 83.1 |
| 23 | 1 | 1 | 547 | 38 | 15 | 23 | 93.9 | 94.9 | 90.7 |
| 23 | 1 | 2 | 503 | 35 | 19 | 16 | 83.9 | 94.4 | 91.3 |
| 23 | 2 | 1 | 454 | 36 | 17 | 19 | 90.6 | 93.8 | 89.6 |
| 23 | 2 | 2 | 440 | 38 | 20 | 18 | 90.0 | 93.6 | 89.5 |
| 24 | 1 | 1 | 572 | 74 | 30 | 44 | 94.4 | 95.1 | 87.4 |
| 24 | 1 | 2 | 511 | 94 | 42 | 52 | 88.4 | 94.5 | 84.3 |
| 25 | 1 | 1 | 548 | 59 | 34 | 25 | 72.2 | 94.9 | 90.3 |
| 25 | 1 | 2 | 525 | 63 | 35 | 28 | 82.7 | 94.7 | 89.3 |
| 25 | 2 | 1 | 441 | 73 | 48 | 25 | 82.7 | 93.7 | 88.0 |
| 25 | 2 | 2 | 450 | 70 | 48 | 22 | 72.1 | 93.8 | 88.9 |
| 26 | 1 | 1 | 559 | 54 | 30 | 24 | 77.6 | 95.0 | 90.7 |
| 26 | 1 | 2 | 498 | 56 | 31 | 25 | 76.4 | 94.4 | 89.4 |
| 26 | 2 | 1 | 455 | 52 | 28 | 24 | 78.7 | 93.8 | 88.6 |
| 26 | 2 | 2 | 425 | 56 | 34 | 22 | 70.5 | 93.4 | 88.2 |
| 27 | 1 | 1 | 550 | 83 | 30 | 53 | 91.3 | 94.9 | 85.3 |
| 27 | 1 | 2 | 546 | 89 | 34 | 55 | 81.5 | 94.9 | 84.8 |
| 27 | 2 | 1 | 500 | 47 | 26 | 21 | 95.3 | 94.4 | 90.2 |
| 27 | 2 | 2 | 479 | 50 | 29 | 21 | 85.7 | 94.2 | 89.8 |
| 28 | 1 | 1 | 550 | 62 | 32 | 30 | 89.7 | 94.9 | 89.5 |
| 28 | 1 | 2 | 517 | 61 | 34 | 27 | 91.5 | 94.6 | 89.4 |
| 28 | 2 | 1 | 471 | 60 | 36 | 24 | 74.5 | 94.1 | 89.0 |
| 28 | 2 | 2 | 431 | 70 | 40 | 30 | 74.2 | 93.5 | 86.5 |
| 29 | 1 | 1 | 602 | 46 | 25 | 21 | 93.5 | 95.3 | 91.9 |
| 29 | 1 | 2 | 537 | 80 | 43 | 37 | 84.3 | 94.8 | 87.9 |
| 29 | 2 | 1 | 460 | 57 | 36 | 21 | 94.0 | 93.9 | 89.3 |
| 29 | 2 | 2 | 430 | 69 | 34 | 35 | 89.3 | 93.5 | 85.3 |
| 30 | 1 | 1 | 580 | 40 | 21 | 19 | 89.8 | 95.2 | 91.9 |
| 30 | 1 | 2 | 569 | 42 | 23 | 19 | 90.3 | 95.1 | 91.7 |
| 30 | 2 | 1 | 495 | 44 | 29 | 15 | 88.3 | 94.3 | 91.3 |
| 30 | 2 | 2 | 456 | 39 | 26 | 13 | 83.5 | 93.9 | 91.0 |
| 31 | 1 | 1 | 610 | 63 | 35 | 28 | 91.5 | 95.4 | 90.8 |
| 31 | 1 | 2 | 576 | 71 | 31 | 40 | 92.0 | 95.1 | 88.2 |
| 31 | 2 | 1 | 501 | 76 | 39 | 37 | 85.6 | 94.4 | 87.0 |
| 31 | 2 | 2 | 458 | 87 | 39 | 48 | 88.4 | 93.9 | 83.4 |
| 32 | 1 | 1 | 549 | 80 | 44 | 36 | 99.0 | 94.9 | 88.3 |
| 32 | 1 | 2 | 507 | 43 | 21 | 22 | 87.0 | 94.5 | 90.1 |
| 32 | 2 | 1 | 461 | 54 | 28 | 26 | 88.6 | 93.9 | 88.3 |
| 32 | 2 | 2 | 420 | 52 | 32 | 20 | 75.7 | 93.3 | 88.6 |
| 33 | 1 | 1 | 573 | 63 | 39 | 24 | 90.4 | 95.1 | 90.9 |
| 33 | 1 | 2 | 526 | 73 | 45 | 28 | 86.0 | 94.7 | 89.4 |
| 33 | 2 | 1 | 473 | 66 | 37 | 29 | 89.6 | 94.1 | 87.9 |
| 33 | 2 | 2 | 437 | 57 | 36 | 21 | 80.9 | 93.6 | 88.8 |
| 34 | 1 | 1 | 553 | 59 | 34 | 25 | 89.5 | 94.9 | 90.4 |
| 34 | 1 | 2 | 535 | 60 | 33 | 27 | 83.0 | 94.8 | 89.7 |
| 34 | 2 | 1 | 482 | 54 | 27 | 27 | 89.2 | 94.2 | 88.6 |
| 34 | 2 | 2 | 434 | 61 | 27 | 34 | 93.5 | 93.5 | 85.7 |
| 35 | 1 | 1 | 544 | 83 | 45 | 38 | 81.6 | 94.9 | 87.9 |
| 35 | 1 | 2 | 521 | 77 | 45 | 32 | 80.5 | 94.6 | 88.5 |
| 35 | 2 | 1 | 441 | 74 | 42 | 32 | 74.1 | 93.7 | 86.4 |
| 35 | 2 | 2 | 433 | 85 | 49 | 36 | 82.7 | 93.5 | 85.2 |
| 36 | 1 | 1 | 588 | 46 | 26 | 20 | 92.9 | 95.2 | 91.8 |
| 36 | 1 | 2 | 531 | 44 | 23 | 21 | 91.0 | 94.7 | 90.8 |
| 36 | 2 | 1 | 484 | 39 | 24 | 15 | 90.2 | 94.2 | 91.1 |
| 36 | 2 | 2 | 423 | 39 | 23 | 16 | 78.8 | 93.4 | 89.6 |
| 37 | 1 | 1 | 559 | 54 | 32 | 22 | 89.0 | 95.0 | 91.1 |
| 37 | 1 | 2 | 533 | 53 | 33 | 20 | 90.7 | 94.7 | 91.0 |
| 37 | 2 | 1 | 486 | 51 | 28 | 23 | 94.2 | 94.2 | 89.5 |
| 37 | 2 | 2 | 424 | 48 | 23 | 25 | 95.1 | 93.4 | 87.5 |

Table S6A. Clusters of the voxelwise paired tests between pipelines for the Face contrast (one-sample t-test on per-participant difference images, n = 33; voxel-level pFWE < .05, no extent minimum), for the first-level t statistic and percent signal change, ordered by peak T within comparison. Comparisons with no suprathreshold voxel are not listed: Optcom > ME-ICA in either measure, and ME-ICA > Optcom in percent signal change. Region is the AAL3 label holding the most voxels of the cluster; "not labeled" marks clusters with no voxel inside an AAL3 region. Extent is in 2 mm voxels. Coordinates are MNI (mm).

| Measure | Comparison | Region (AAL3) | Extent (voxels) | Peak T | Peak x, y, z | Peak pFWE |
| --- | --- | --- | --- | --- | --- | --- |
| First-level t | Optcom > SimpleSum | Lingual_L | 473 | 11.56 | -24, -92, -18 | < .001 |
| First-level t | Optcom > SimpleSum | Occipital_Inf_R | 482 | 10.61 | 40, -78, -16 | < .001 |
| First-level t | Optcom > SimpleSum | Frontal_Inf_Oper_R | 71 | 8.86 | 40, 2, 26 | < .001 |
| First-level t | Optcom > SimpleSum | Insula_L | 46 | 8.13 | -28, 16, -2 | < .001 |
| First-level t | Optcom > SimpleSum | Precentral_L | 24 | 8.01 | -38, -2, 24 | < .001 |
| First-level t | Optcom > SimpleSum | Supp_Motor_Area_L | 56 | 7.20 | -4, 10, 42 | .003 |
| First-level t | Optcom > SimpleSum | ACC_sup_R | 6 | 7.10 | 10, 22, 26 | .004 |
| First-level t | Optcom > SimpleSum | Temporal_Mid_R | 21 | 7.04 | 50, -22, -16 | .005 |
| First-level t | Optcom > SimpleSum | Precentral_L | 8 | 6.96 | -34, -6, 36 | .006 |
| First-level t | Optcom > SimpleSum | Fusiform_L | 5 | 6.84 | -32, -22, -32 | .008 |
| First-level t | Optcom > SimpleSum | Fusiform_R | 3 | 6.75 | 36, -12, -36 | .010 |
| First-level t | Optcom > SimpleSum | Insula_R | 11 | 6.65 | 34, 16, -2 | .013 |
| First-level t | Optcom > SimpleSum | Cerebellum_Crus1_L | 5 | 6.54 | -42, -50, -30 | .017 |
| First-level t | Optcom > SimpleSum | Cuneus_R | 11 | 6.54 | 8, -76, 38 | .017 |
| First-level t | Optcom > SimpleSum | Calcarine_R | 2 | 6.52 | 18, -102, 4 | .018 |
| First-level t | Optcom > SimpleSum | Fusiform_L | 6 | 6.34 | -34, -8, -40 | .028 |
| First-level t | Optcom > SimpleSum | Temporal_Inf_R | 1 | 6.13 | 46, -54, -24 | .045 |
| First-level t | Optcom > SimpleSum | Occipital_Mid_L | 1 | 6.11 | -32, -96, 2 | .048 |
| First-level t | SimpleSum > Optcom | Frontal_Sup_Medial_L | 49 | 9.89 | -8, 26, 48 | < .001 |
| First-level t | SimpleSum > Optcom | Thal_VPL_R | 46 | 8.13 | 18, -24, -2 | < .001 |
| First-level t | SimpleSum > Optcom | Temporal_Sup_R | 61 | 7.94 | 52, -32, 10 | < .001 |
| First-level t | SimpleSum > Optcom | Fusiform_R | 49 | 7.80 | 38, -52, -10 | < .001 |
| First-level t | SimpleSum > Optcom | Frontal_Sup_Medial_L | 18 | 7.45 | -6, 38, 44 | .002 |
| First-level t | SimpleSum > Optcom | Temporal_Sup_R | 3 | 6.77 | 46, -38, 18 | .010 |
| First-level t | SimpleSum > Optcom | not labeled | 5 | 6.58 | -36, -48, -6 | .016 |
| First-level t | SimpleSum > Optcom | ACC_sup_L | 1 | 6.56 | 0, 36, 30 | .016 |
| First-level t | SimpleSum > Optcom | not labeled | 3 | 6.46 | -28, -24, -4 | .021 |
| First-level t | SimpleSum > Optcom | Frontal_Mid_2_R | 2 | 6.38 | 44, 12, 50 | .025 |
| First-level t | SimpleSum > Optcom | Amygdala_L | 6 | 6.34 | -22, -2, -10 | .027 |
| First-level t | SimpleSum > Optcom | Fusiform_L | 3 | 6.32 | -30, -40, -18 | .029 |
| First-level t | SimpleSum > Optcom | Frontal_Mid_2_R | 1 | 6.29 | 50, 14, 42 | .031 |
| First-level t | SimpleSum > Optcom | Supp_Motor_Area_L | 6 | 6.26 | -4, 14, 58 | .034 |
| First-level t | SimpleSum > Optcom | Lingual_R | 1 | 6.12 | 6, -72, -4 | .047 |
| First-level t | SimpleSum > Optcom | Thal_MGN_L | 3 | 6.11 | -18, -26, -2 | .047 |
| First-level t | SimpleSum > Optcom | ACC_pre_L | 1 | 6.10 | -2, 48, 12 | .048 |
| First-level t | ME-ICA > Optcom | Occipital_Mid_L | 7 | 6.12 | -32, -90, 20 | .018 |
| First-level t | ME-ICA > Optcom | not labeled | 5 | 6.11 | 24, -52, 42 | .018 |
| First-level t | ME-ICA > Optcom | Insula_R | 13 | 6.00 | 36, 18, -4 | .023 |
| First-level t | ME-ICA > Optcom | Calcarine_L | 5 | 5.96 | 0, -82, -10 | .026 |
| First-level t | ME-ICA > Optcom | Parietal_Sup_L | 8 | 5.93 | -22, -64, 46 | .028 |
| First-level t | ME-ICA > Optcom | Cuneus_L | 2 | 5.79 | -14, -76, 26 | .038 |
| First-level t | ME-ICA > Optcom | Occipital_Inf_L | 2 | 5.78 | -48, -72, -16 | .039 |
| First-level t | ME-ICA > Optcom | Cerebellum_Crus1_R | 3 | 5.76 | 38, -72, -22 | .041 |
| First-level t | ME-ICA > Optcom | Occipital_Inf_R | 4 | 5.75 | 40, -82, -16 | .042 |
| First-level t | ME-ICA > Optcom | Cerebellum_Crus1_L | 1 | 5.69 | -46, -66, -22 | .049 |
| Percent signal change | Optcom > SimpleSum | Cerebellum_Crus1_L | 874 | 10.20 | -40, -62, -22 | < .001 |
| Percent signal change | Optcom > SimpleSum | Cerebellum_6_R | 601 | 9.55 | 36, -80, -18 | < .001 |
| Percent signal change | Optcom > SimpleSum | Insula_L | 185 | 9.31 | -30, 18, -2 | < .001 |
| Percent signal change | Optcom > SimpleSum | Insula_R | 116 | 8.91 | 36, 18, -2 | < .001 |
| Percent signal change | Optcom > SimpleSum | Precentral_R | 151 | 8.31 | 40, 4, 28 | < .001 |
| Percent signal change | Optcom > SimpleSum | Precentral_L | 65 | 8.25 | -38, 2, 24 | < .001 |
| Percent signal change | Optcom > SimpleSum | Supp_Motor_Area_L | 58 | 8.15 | 4, 14, 46 | < .001 |
| Percent signal change | Optcom > SimpleSum | Hippocampus_R | 28 | 7.97 | 24, -34, -6 | < .001 |
| Percent signal change | Optcom > SimpleSum | Calcarine_L | 15 | 7.86 | 0, -90, -10 | < .001 |
| Percent signal change | Optcom > SimpleSum | Precentral_L | 14 | 7.22 | -36, -4, 36 | .003 |
| Percent signal change | Optcom > SimpleSum | Cingulate_Post_L | 79 | 7.12 | -2, -36, 24 | .003 |
| Percent signal change | Optcom > SimpleSum | Parietal_Inf_L | 9 | 6.69 | -32, -50, 38 | .010 |
| Percent signal change | Optcom > SimpleSum | Hippocampus_R | 10 | 6.55 | 20, -8, -18 | .014 |
| Percent signal change | Optcom > SimpleSum | Temporal_Mid_R | 7 | 6.42 | 50, -22, -14 | .018 |
| Percent signal change | Optcom > SimpleSum | Lingual_R | 1 | 6.38 | 18, -48, -12 | .020 |
| Percent signal change | Optcom > SimpleSum | Frontal_Inf_Oper_R | 1 | 6.36 | 46, 8, 16 | .021 |
| Percent signal change | Optcom > SimpleSum | not labeled | 1 | 6.19 | -6, -94, -18 | .032 |
| Percent signal change | Optcom > SimpleSum | not labeled | 2 | 6.15 | 44, 6, 18 | .035 |
| Percent signal change | Optcom > SimpleSum | ACC_sup_R | 1 | 6.02 | 10, 26, 24 | .047 |
| Percent signal change | SimpleSum > Optcom | Thal_VPL_R | 14 | 7.43 | 16, -24, -2 | .002 |
| Percent signal change | SimpleSum > Optcom | Temporal_Sup_R | 18 | 7.29 | 56, -22, 0 | .002 |
| Percent signal change | SimpleSum > Optcom | ACC_pre_L | 8 | 7.10 | -2, 48, 10 | .004 |
| Percent signal change | SimpleSum > Optcom | Amygdala_L | 13 | 7.10 | -24, -2, -12 | .004 |
| Percent signal change | SimpleSum > Optcom | Frontal_Sup_Medial_L | 13 | 6.92 | -6, 38, 44 | .006 |
| Percent signal change | SimpleSum > Optcom | Temporal_Sup_R | 4 | 6.84 | 52, -32, 10 | .007 |
| Percent signal change | SimpleSum > Optcom | not labeled | 2 | 6.27 | -38, -48, -6 | .026 |
| Percent signal change | SimpleSum > Optcom | Frontal_Sup_2_L | 11 | 6.26 | -14, 22, 54 | .027 |
| Percent signal change | SimpleSum > Optcom | Angular_L | 1 | 6.10 | -48, -66, 24 | .039 |
| Percent signal change | SimpleSum > Optcom | Frontal_Sup_Medial_L | 1 | 6.00 | -10, 28, 50 | .049 |

Table S6B. Clusters of the voxelwise paired tests between pipelines for the Motor contrast (one-sample t-test on per-participant difference images, n = 33; voxel-level pFWE < .05, no extent minimum), for the first-level t statistic and percent signal change, ordered by peak T within comparison. Comparisons with no suprathreshold voxel are not listed: Optcom > ME-ICA in either measure, and SimpleSum > Optcom and ME-ICA > Optcom in percent signal change. Region is the AAL3 label holding the most voxels of the cluster; "not labeled" marks clusters with no voxel inside an AAL3 region. Extent is in 2 mm voxels. Coordinates are MNI (mm).

| Measure | Comparison | Region (AAL3) | Extent (voxels) | Peak T | Peak x, y, z | Peak pFWE |
| --- | --- | --- | --- | --- | --- | --- |
| First-level t | Optcom > SimpleSum | Calcarine_R | 10 | 6.55 | 6, -88, 0 | .015 |
| First-level t | Optcom > SimpleSum | not labeled | 8 | 6.50 | 42, -42, -8 | .017 |
| First-level t | Optcom > SimpleSum | Supp_Motor_Area_R | 1 | 6.29 | 10, -4, 50 | .028 |
| First-level t | Optcom > SimpleSum | Occipital_Sup_L | 1 | 6.24 | -12, -90, 6 | .031 |
| First-level t | Optcom > SimpleSum | Calcarine_L | 3 | 6.18 | -6, -90, -2 | .036 |
| First-level t | Optcom > SimpleSum | Occipital_Sup_R | 1 | 6.11 | 14, -94, 18 | .043 |
| First-level t | SimpleSum > Optcom | Temporal_Sup_L | 10 | 6.67 | -42, -18, -6 | .011 |
| First-level t | ME-ICA > Optcom | not labeled | 11 | 6.37 | 16, 10, 34 | .011 |
| First-level t | ME-ICA > Optcom | Frontal_Inf_Oper_L | 5 | 5.96 | -56, 14, 20 | .029 |
| First-level t | ME-ICA > Optcom | Frontal_Inf_Tri_L | 1 | 5.76 | -42, 18, 28 | .045 |
| Percent signal change | Optcom > SimpleSum | Supp_Motor_Area_R | 53 | 8.15 | 10, -4, 50 | < .001 |
| Percent signal change | Optcom > SimpleSum | Cerebellum_Crus1_L | 14 | 7.69 | -44, -66, -26 | < .001 |
| Percent signal change | Optcom > SimpleSum | Postcentral_R | 16 | 7.60 | 44, -20, 48 | .001 |
| Percent signal change | Optcom > SimpleSum | Frontal_Inf_Tri_L | 12 | 7.41 | -54, 18, 28 | .002 |
| Percent signal change | Optcom > SimpleSum | Cingulate_Post_R | 24 | 7.21 | 2, -46, 22 | .003 |
| Percent signal change | Optcom > SimpleSum | not labeled | 22 | 7.16 | 42, -42, -8 | .003 |
| Percent signal change | Optcom > SimpleSum | Cerebellum_Crus1_R | 26 | 7.04 | 32, -60, -36 | .004 |
| Percent signal change | Optcom > SimpleSum | Parietal_Inf_L | 40 | 6.92 | -32, -50, 38 | .005 |
| Percent signal change | Optcom > SimpleSum | Temporal_Mid_L | 3 | 6.73 | -60, -48, 6 | .008 |
| Percent signal change | Optcom > SimpleSum | Precentral_L | 4 | 6.72 | -36, -4, 34 | .009 |
| Percent signal change | Optcom > SimpleSum | Precentral_L | 8 | 6.63 | -46, 0, 42 | .011 |
| Percent signal change | Optcom > SimpleSum | Temporal_Mid_L | 3 | 6.56 | -58, -52, 22 | .012 |
| Percent signal change | Optcom > SimpleSum | Temporal_Mid_R | 4 | 6.48 | 52, -44, 2 | .015 |
| Percent signal change | Optcom > SimpleSum | not labeled | 2 | 6.36 | -12, -6, 56 | .020 |
| Percent signal change | Optcom > SimpleSum | Temporal_Sup_R | 2 | 6.34 | 50, -24, 16 | .021 |
| Percent signal change | Optcom > SimpleSum | Thal_VPL_R | 14 | 6.23 | 16, -22, 6 | .027 |
| Percent signal change | Optcom > SimpleSum | Parietal_Sup_L | 2 | 6.19 | -26, -62, 42 | .030 |
| Percent signal change | Optcom > SimpleSum | Cerebellum_Crus1_L | 7 | 6.18 | -32, -58, -34 | .031 |
| Percent signal change | Optcom > SimpleSum | Calcarine_L | 2 | 6.16 | -12, -88, 6 | .032 |
| Percent signal change | Optcom > SimpleSum | Cerebellum_6_L | 1 | 5.99 | -20, -60, -30 | .049 |
